# Short aromatic peptides facilitate multiphase condensates in *E. coli*

**DOI:** 10.64898/2026.12.15.774341

**Authors:** Rachel S. Fisher, Natalie R. Ling, Heather Binion, Allie C. Obermeyer

**Affiliations:** Department of Chemical Engineering, Columbia University, New York, NY 10027

## Abstract

Biomolecular condensates are important to biological processes as the phase separated domains help organize biomacromolecules within the cell. Phase separation is driven by a range of weak, multivalent interactions, and both electrostatic and π-π interactions between charged and aromatic residues of intrinsically disordered proteins have been identified as critical contributors to condensate formation. In bacterial condensates, cationic residues confined to short, disordered peptide tags have been shown to promote phase separation, but similar aromatic sequences have yet to be explored. Here, we created a panel of seven short aromatic tags to isolate how the three aromatic amino acids, phenylalanine (F), tyrosine (Y), and tryptophan (W), facilitated the formation of protein-based condensates. We varied aromatic residue identity, density, and patterning of the six amino acid tags appended to green fluorescent protein to understand and distinguish the contributions of the phenyl, phenol, and indole groups. We observed that just two aromatic amino acid substitutions could drive intracellular phase separation of a globular protein. The condensed protein remained dynamic, with the mobile fraction of the aromatic tagged GFP decreasing with an increasing number of phenylalanine substitutions to the tag. We then explored the interplay between cation-π and π-π interactions by introducing a cationic tagged mScarlet-I and showed how aromatic tag sequence controlled whether GFP and mScarlet co-localized within condensates or formed de-mixed, multiphase structures *in vivo*. In this work, we established that two to six aromatic residues provide sufficient self-interactions to facilitate condensate formation and control multiphase structures within *E. coli*. We show that these minimal peptide tags provide another tool to engineer synthetic biomolecular condensates.

## Introduction

The formation of biomolecular condensates through phase separation of biomacromolecules provides a mechanism for organizing cellular processes, playing a crucial role in protein homeostasis, RNA processing, and stress response.^1,2^ Phase separation is driven by weak, multivalent interactions including electrostatic, hydrophobic, π-π, and cation-π interactions, as well as hydrogen bonding. The diversity of these interactions lead to a broad range of condensates that co-exist within cells each with distinct roles, and depending on protein identity or RNA sequence, complex architectures or higher order assemblies can form.^3,4^ A number of endogenous biomolecular condensates including P-bodies, stress granules, and nucleoli are believed to form primarily through heterotypic interactions between multiple proteins or nucleic acids. Some components of endogenous condensates, like fused in sarcoma (FUS) proteins or tau proteins, are also capable of self-interactions that can lead to solid-like features or undergo homotypic phase separation *in vitro*.^5–7^ For many of these condensates, aromatic residues have been shown to be critical for both types of phase separation.^8–10^

Within the prevailing stickers-and-spacers framework describing the multivalent interactions that promote phase separation, aromatic and charged sticker residues or regions drive associative interactions, while flexible spacer residues are non-interacting regions that modulate solubility and chain dynamics.^8,11,12^ To elucidate how the composition of intrinsically disordered proteins (IDPs) contributes to condensate structures, previous work has defined a molecular grammar of phase separation that mapped specific amino acid identities to distinct condensate properties.^8^ Specifically, tyrosine has emerged as a primary driver of endogenous condensate formation as evidenced by the drastic increase in the saturation concentration of condensate formation as a result of bulk tyrosine-to-phenylalanine substitutions in FUS and hnRNPA1 LCD proteins.^8,10^ Aromatic residues were more broadly shown to function as stickers, as phenylalanine-to-alanine mutations in a truncated peptide fragment of a histidine-rich beak protein droplet similarly resulted in an increased saturation concentration.^13^ Experimental and theoretical evidence indicates that aromatic residues are not interchangeable in intrinsically disordered regions (IDRs) responsible for phase separation and underscores the sensitivity of phase separation to aromatic content. ^8,10,14^ A minimum number of aromatic residues is necessary to form a given condensate while conversely, excessive aromatic clustering can lead to more solid-like structures or protein aggregation.^7,9^ With regards to minimal sequences, aromatic peptides like diphenylalanine or tetrapeptides can undergo phase separation *in vitro* to form structures spanning fibril assemblies to liquid-like droplets.^15–17^ Consequently, it is critical to define the specific interactions mediated by each aromatic amino acid and systematically compare tyrosine (Y), phenylalanine (F), and tryptophan (W). Understanding how varying the composition of aromatic residues tunes the strength of non-covalent interactions also provides a foundation for the design of synthetic condensates, as differences in strength of interaction in a multicomponent system can then be engineered to drive the coexistence of immiscible, multiphase architectures.^3,4,18^

In this work, we set out to see if short peptide tags consisting of aromatic residues could drive phase separation of model proteins in *E. coli* and explore the resulting condensate properties. We have analogously shown that cationic peptide tags appended to fluorescent proteins provide a versatile platform to study intracellular phase separation driven by electrostatic interactions.^19–21^ For example, using short, charged tags we demonstrated that both charge distribution and amino acid identity dictated bacterial condensate formation. To probe a complementary set of non-covalent interactions, we designed a panel of seven aromatic tags of varying aromatic composition and observed condensate structures of GFP both in the crowded cytoplasm within bacteria and in a simplified buffer. We measured the resulting condensate properties of select variants within *E. coli* and showed that ribosomal proteins did not co-localize with the aromatic tagged proteins in the condensates, suggesting that RNA was not required for phase separation. We then purified these variants and saw sequence-dependent mesoscale structures spanning liquid-like droplets to aggregates in the presence of a crowding agent. Finally, with a complementary cationic tagged protein, we observed select aromatic tagged variants forming multiphase condensate structures. Given the wide range of condensate structures observed by tuning the aromatic composition, we showed that short aromatic tags can be used as design motifs to control the dynamic properties of condensates and the localization of proteins within condensates.

## Results and Discussion

To ascertain if aromatic tags were sufficient to drive condensate formation, we designed a panel of seven GFP variants with short, six amino acid C-terminal peptide tags. We used a net neutral variant, GFP(0), derived from superfolder GFP, as the base to minimize potential competing electrostatic interactions and varied the number and types of aromatic residues on the tag. First, we designed peptide tags with two aromatic residues, GGYGYG, GGWGWG, and GGFGFG, where G is glycine, Y tyrosine, W tryptophan, and F phenylalanine (Figure 1A). For these tags with two aromatic residues, we used glycine spacers given the conformational flexibility and lack of chemical functionality. We designed four additional tags entirely comprised of aromatic amino acids to probe the contributions of the different aromatic amino acids. YFFYFF and WFFWFF included diphenylalanine repeats since they have been associated with self-assembly and fibril formation, and we included either tyrosine or tryptophan to see if their contributing interactions could be distinguished given their unique side groups.^17,22,23^ For the tryptophan variant, we used sequential substitutions of the phenyl group of F to the phenol group of Y to create WYFWYF and WYYWYY to observe how the additional hydrogen bonding interactions would affect condensation. For simplicity, we primarily refer to the aromatic tagged GFP(0) by the tag sequence, nominally shortened aromatic tagged GFP(0) to aromatic GFP, and have arranged the panel of aromatic GFP depending on the quantity of aromatic substitutions and the tag grand average of hydropathy value (Table S1).^24^

**Figure 1.**
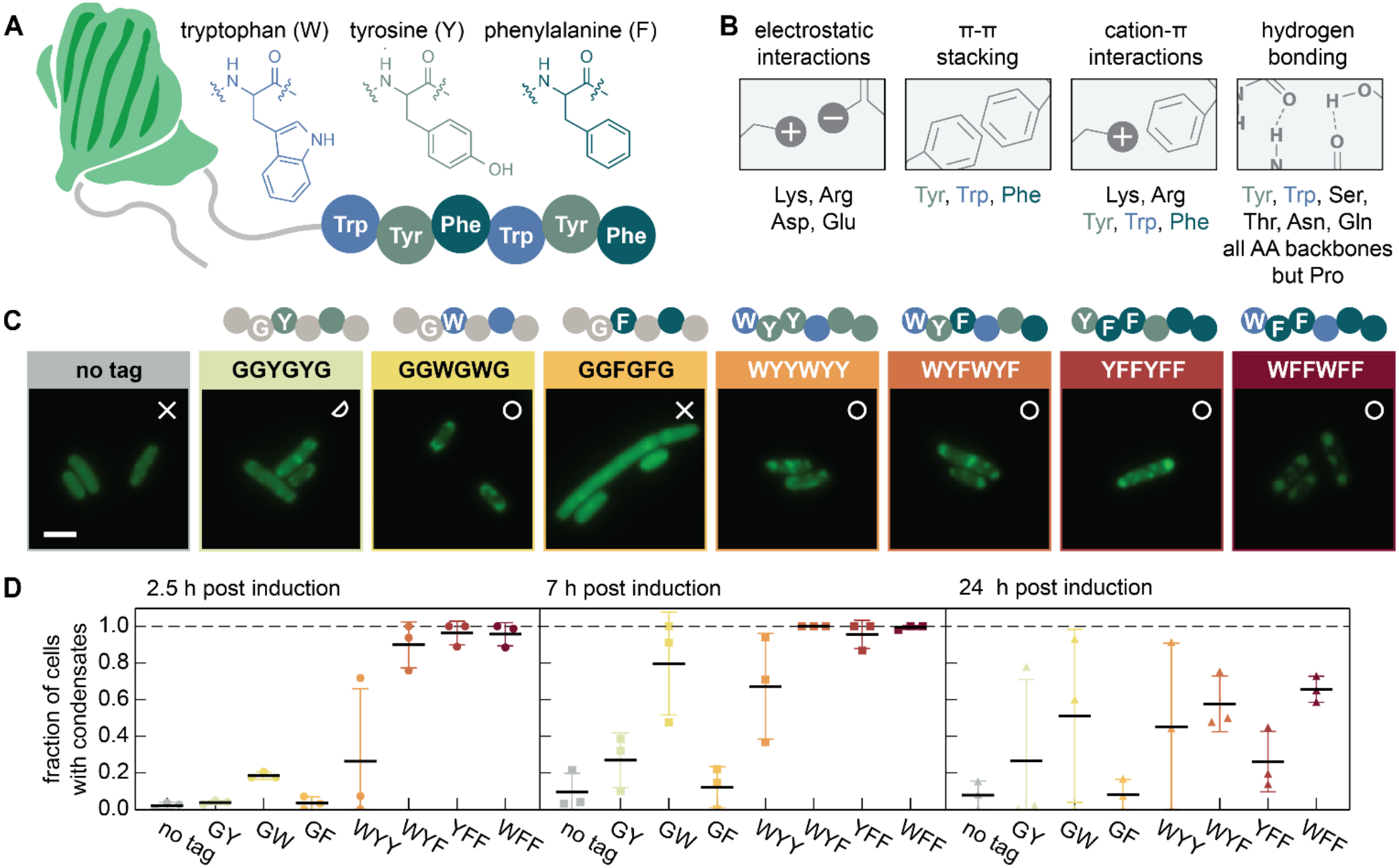
Formation of condensates in *E. coli* expressing GFP with short aromatic tags. **A)** Schematic of the short C-terminal hexapeptide aromatic tag, WYFWYF, and the chemical structures of tyrosine (Y), tryptophan (W), and phenylalanine (F). **B)** Illustration of possible side chain interactions that promote condensate formation. **C)** Representative widefield fluorescence microscopy images of *E. coli* expressing GFP with varying aromatic tags at 7 h post induction. Heterogeneous cellular distribution of the aromatic GFP from *in vivo* phase separation was prominent in the GFP with tags consisting of six aromatic residues. Circles indicate distinct condensate formation within *E. coli*, semicircles indicate inconsistent or moderate condensate formation, and × indicates homogeneous protein distribution throughout the cell. **D)** Characterization of condensate formation within cell populations at 2.5 h (●), 7 h (■) and 24 h (▲) post induction. Images from individual replicates were segmented with MicrobeJ and condensate formation was determined with MATLAB code. Individual points represent biological replicates (n = 3), black bars represent the mean, and error bars represent the standard deviation. At least 11 cells were analyzed per replicate. Scale bar, 2 µm.

### Short aromatic tags are sufficient to drive condensate formation in *E. coli*

To evaluate the number and identity of aromatic residues necessary to drive condensation of a model globular protein, we first overexpressed each aromatic GFP variant in *E. coli* to test if phase separation occurred *in vivo*. We imaged the cells at several time points after inducing GFP expression to visually evaluate if condensates formed (Figure S1). Images were then segmented and quantified for the fraction of cells with condensates in each sample population using a fluorescence ratio threshold (Figure S2, S3).^20^ At 2.5 h post induction, we observed clear, well-formed condensates in over 75% of cells expressing WYFWYF, YFFYFF, and WFFWFF (Figure 1D). The fraction of cells with condensates was variable for *E. coli* expressing WYYWYY, highlighting the importance of phenylalanine in driving phase separation at earlier timepoints when protein concentrations are low (Figure S4B). For the double substituted variants and the no tag control, cell populations largely showed homogeneous GFP distribution throughout the cell, while the fully aromatic variants largely had a high fraction of cells with condensates. Interestingly, at this early time point we note that the two W residues in GGWGWG were capable of consistently driving condensate formation in a modest fraction of cells whereas the fully aromatic WYYWYY inconsistently drove condensate formation. The stark differences depending on the precise sequence indicates that both the overall number of aromatic residues and their identity affect condensate formation.

As intracellular protein concentration further increased, the double substituted variants also began to form condensates in a large portion of the cells by 7 h post induction (Figure 1D). GGWGWG promoted condensate formation in the highest fraction of cells among these variants, reaching a fraction of condensate formation with similar levels of partitioning to that of WYYWYY despite having four fewer aromatic residues (Figure S4B). This suggests that W, relative to Y, was more important for driving condensate formation within *E. coli*. We also note that the localization of the condensates with partitioned aromatic GFP were distinct from previously observed condensates in *E. coli*, as some aromatic variants formed condensates throughout the cell (Figure 1C). Condensates formed primarily through electrostatic or hydrophobic interactions between natural or synthetic proteins consistently localized at the polar ends of the cell (Figure S1).^19–21,25–28^ The average condensate intensity to cytoplasm intensity ratio of aromatic condensates present at 7 h post induction reached similar levels of partitioning compared to the electrostatic-driven condensates (Figure S3). We observed the transient nature of these condensates in *E. coli*, as most of the variants exhibited a decrease in the fraction of cells containing condensates (Figure 1D) by 24 h post induction. We attributed this shift to either changes in the cytoplasm environment or aromatic GFP concentrations surpassing the high concentration binodal boundary for phase separation. Many of the condensates observed at earlier timepoints were no longer visible and GFP was uniformly distributed throughout the cell (Figure S1), indicative of reversible condensate formation within the cytoplasm. To further probe the nature of the condensed phases formed, we sought to determine if the condensates driven by π-interactions of the aromatic residues included or excluded cellular RNAs.

While self-interactions to drive phase separation are possible with aromatic residues, the crowded cellular environment contains many biomacromolecules capable of multivalent interactions. Previously, we have shown that condensate formation within *E. coli* expressing GFP(0) with cationic tags was driven by complex coacervation with the negatively charged phosphodiester backbone of RNA.^20^ As π aromatic IDPs and nucleobases can interact through π-π stacking, we wanted to determine if these short aromatic peptides primarily relied on homotypic π-π interactions or some interaction with nucleotide bases.^29^ We expressed the aromatic GFP in an *E. coli* strain with ribosomes labeled with mScarlet. The fluorescently labeled ribosomal protein bL9 (50S ribosomal protein L9) was used as a proxy for RNA and showed a clear exclusion from the aromatic variants that formed condensates, unlike for condensates formed with cationic tags (Figure 2).^30^ For variants with visible condensates, WYFWYF, YFFYFF, and WFFWFF, the exclusion of ribosomes from these GFP-enriched regions was apparent. For the variants without condensates, the ribosomes remained distributed throughout the cell. While indirect, the exclusion of the ribosomal protein from the condensates suggests that RNA-GFP interactions do not contribute to the *in vivo* phase separation of the aromatic GFPs. Additionally, during confocal imaging of these cells, we also observed that the strongly partitioned condensates had voids within them, with staining potentially indicating the voids were enriched in nucleic acids (Figure S5). With an improved understanding of the composition of the observed puncta, we then sought to determine if these protein-rich regions displayed liquid-like behavior or behaved more like solid inclusions.

**Figure 2.**
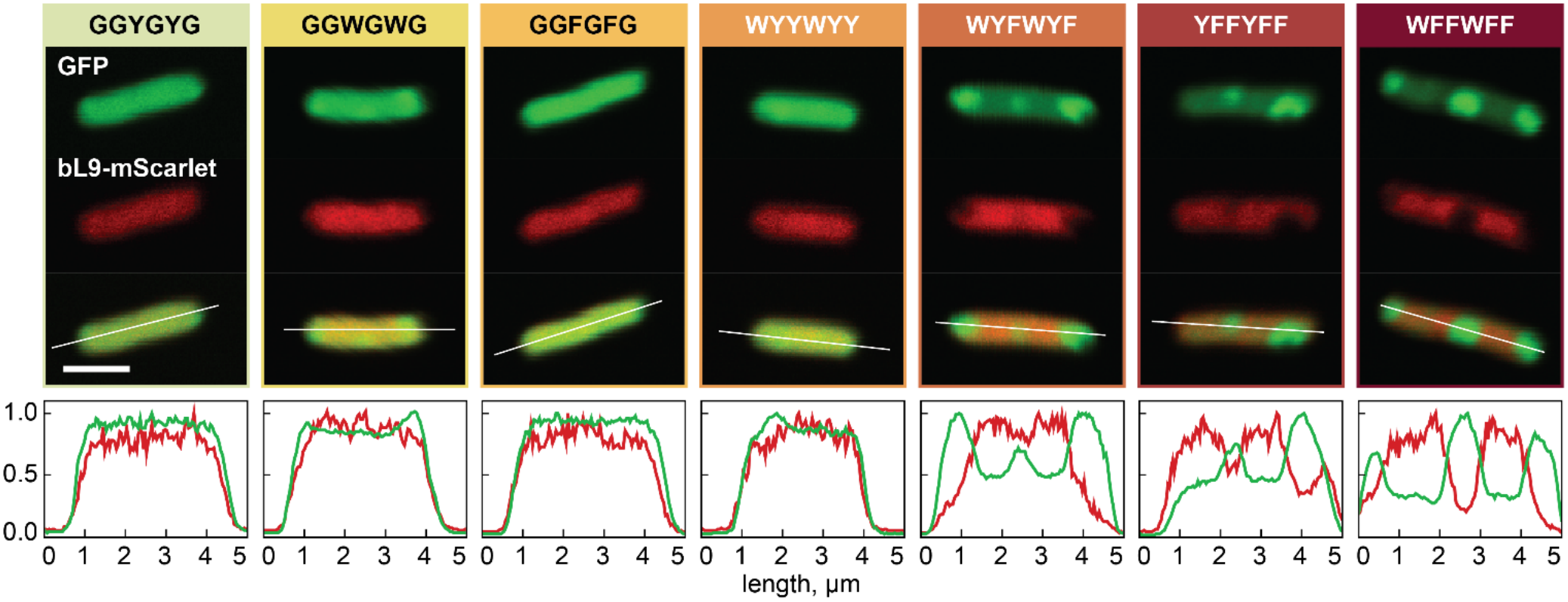
Partitioning behavior of ribosomal proteins into condensates with aromatic tagged GFP. Confocal microscopy images of *E. coli* with mScarlet-tagged ribosomal protein (bL9-mScarlet) and aromatic GFP at 7 h post induction. One representative cell per variant was chosen for line scan analysis, with fluorescence intensity normalized per channel per cell. For the variants with condensates, ribosomal proteins were largely excluded. Scale bar, 2 µm.

### Aromatic GFP condensates are dynamic and sequence dependent

We first investigated condensate dynamics through fluorescence recovery after photobleaching (FRAP) analysis. We tested the fully aromatic variants since they more readily formed distinct condensates. Cells with only two condensates were selected for comparison between variants with the bleach location isolated to one of the two condensates (Figure 3A). Condensates for all aromatic tag variants displayed some recovery within 60 s of bleaching (Figure 3B), though there were striking differences in the mobile fraction and rate of recovery depending on the number of phenylalanine residues. With the WYYWYY variants, we found that the GFP intensity recovered to approximately 50% of its initial value over the course of just ∼10 s. For condensates in *E. coli*, this approximates the maximum recovery since about half of the GFP within the cell was bleached. This tyrosine-rich sequence showed similar dynamic behavior to electrostatically driven condensates with partitioned cationic-tagged GFP or shock protein Asr and the liquid-like condensates of mimetic spider silk minispidroin NT2RepCT expressed in *E. coli*.^21,25,27,28^ As two phenylalanine residues were substituted in for tyrosine residues, the rate of recovery for the WYFWYF variant decreased with only ∼30% recovery observed after 20 s (Figure 3C). As the phenylalanine content further increased and FF dipeptide motifs were introduced, YFFYFF and WFFWFF showed even lower recovery, with approximately 20% fluorescence recovery after 50 s, which could be attributed to a slower rate of diffusion or stronger intermolecular interactions within these phenylalanine-rich condensates. The rate of recovery, t_1/2_, was increasingly slower from WYYWYY, WYFWYF, YFFYFF, to WFFWFF, reflecting how the quantity of phenylalanine residues altered the mobility of partitioned aromatic GFP within the condensates (Figure 3D). In a condensate microenvironment driven by aromatic residues, an increase in phenylalanine substitutions and the resulting average hydropathy of the tag corresponded to a decrease in protein mobility (SI Table 1).^24^ Further sequence perturbations could be used to decouple the role of π-π contributions from hydrophobic interactions in driving these differences in condensate dynamics, but the observed solid-like nature for tags with two phenylalanine pairs is consistent with the known fiber-forming behavior for diphenylalanine peptides.^15,22^ The FRAP measurements were unable to distinguish between YFFYFF and WFFWFF, and instead, warrants further investigation into the individual contributions of tyrosine or tryptophan to condensate dynamics and potential aging that is beyond the scope of this work. Only cells with two condensates localized at the poles were chosen for FRAP analysis given the cell size and bleaching radius, so the measured properties do not represent the smaller clusters seen for some of the aromatic GFP variants. The observed variability in the liquid-like behavior of the condensates provides experimental evidence that aromatic residues can act as potent stickers for tunable condensates within *E. coli*, with only a few aromatic residues (∼6 amino acids) driving phase separation when appended to a much larger globular protein (∼250 amino acids).

**Figure 3.**
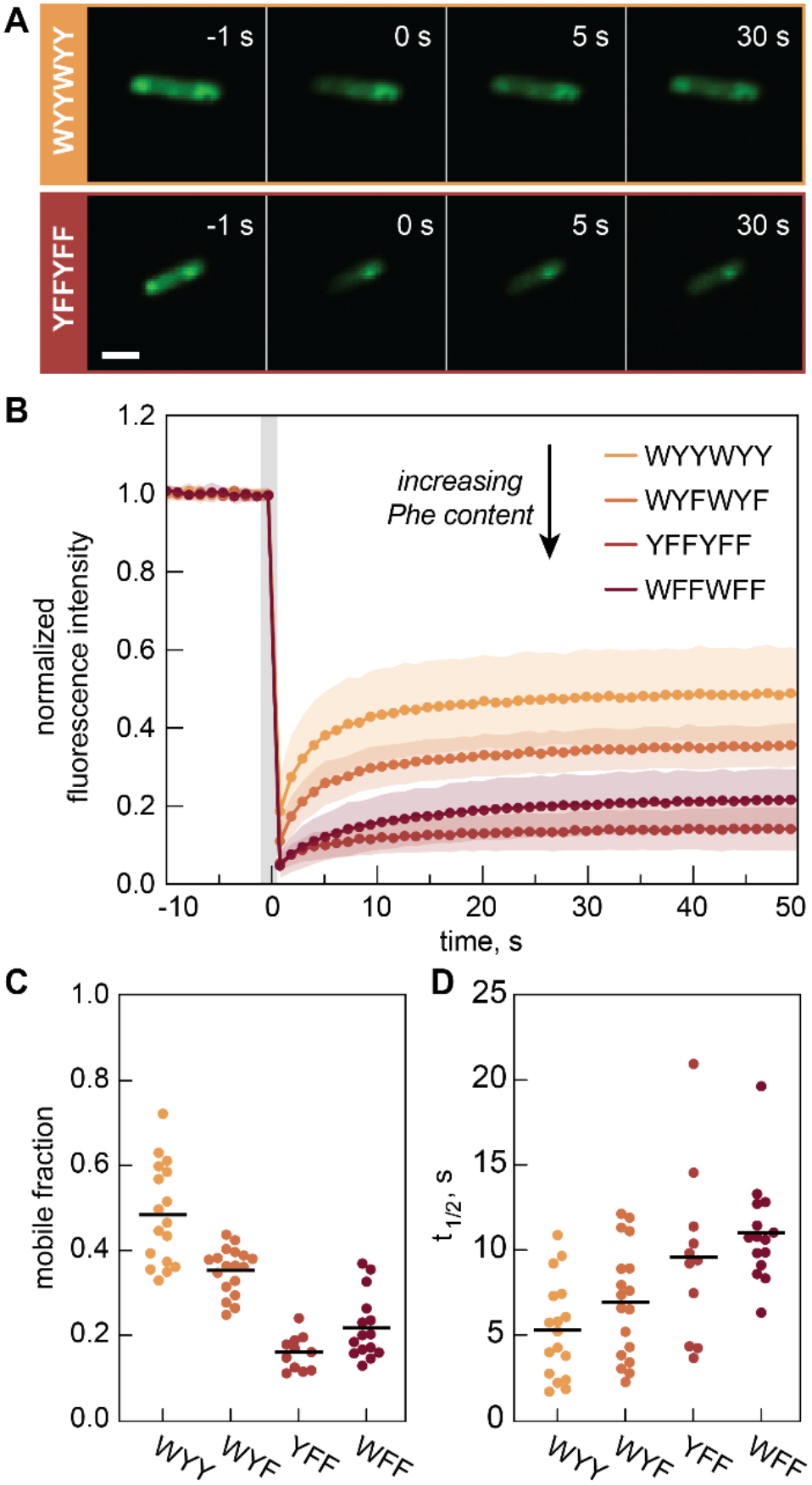
Dynamic properties of condensates within *E. coli* expressing aromatic tagged GFP. **A)** Representative fluorescence recovery after photobleaching innages of *E. coli* expressing WYYWYY and YFFYFF. **B)** Average recovery curves over time for condensates in *E. coli* expressing GFPs with fully aromatic tags. Slower recovery was observed for condensates with phenylalanine in the hexapeptide tag. Individual fluorescence curves were fit to single exponential equations to determine the **C)** mobile fraction and **D)** recovery half life of the GFP in the condensates. For the fluorescence recovery curve, points represent the mean fluorescence intensity of cells (n = 17, 18, 11, 15) compiled across three biological replicates per aromatic variant and the shaded region represents the standard deviation. For the mobile fraction and recovery half life, data points represent individual cells and the black line represents the mean value. Scale bar, 2 µpm.

Given the distinct behavior of these aromatic proteins within *E. coli*, we next wanted to see if the short aromatic tags similarly affected condensate properties in a simplified, *in vitro* system. All aromatic tagged GFP(0) variants were expressed and purified (Figure S6, S7), and unsurprisingly, the aromatic tag led to protein precipitation almost immediately when transferred from the high salt, high imidazole buffer used for immobilized metal affinity chromatography to a low salt, low imidazole solution. Since the aromatic GFP had a high propensity for self-interaction, the purified proteins used for *in vitro* experiments were frozen in the purification buffer (50 mM NaH_2_PO_4_, 300 mM NaCl, 250 mM imidazole, pH 8.0) for storage and only dialyzed into a low salt buffer (10 mM tris, pH 8.0) prior to imaging. While purified GFP(0) with no tag was stable in the low salt buffer above 5 mg/mL, the aromatic GFPs were only stable up to ∼0.2 mg/mL depending on the aromatic sequence. For all *in vitro* samples, the GFP concentration was diluted to 0.12 mg/mL in 8% w/v polyethylene glycol (PEG, M_n_ = 6,000) to induce phase separation. PEG is commonly used as a crowding agent to mimic the high macromolecule concentration in cells, though the observed phase separation of GFP in the presence of PEG did not indicate that aromatic tags alone promote phase separation.^31^ However, the resulting GFP condensate structures allowed us to observe how aromatic tags contributed to deviations from the droplets observed in the no tag variant towards solid aggregates. Both GFP(0) with no tag and GGYGYG formed round droplets after the addition of PEG, as observed both in the brightfield and fluorescence images (Figure 4A). GGWGWG, GGFGFG, WYYWYY, and WYFWYF also had distinguishable droplet-like structures, though GGWGWG and WYYWYY also showed visible aggregation between droplets. YFFYFF and WFFWFF, following the addition of PEG, formed only amorphous aggregates, suggesting strong self-interactions driven by the presence of the diphenylalanine pairs (Figure 4A) consistent with the less dynamic behavior observed within *E. coli*. To check if the roles of different non-covalent interactions could be distinguished, we used increasing concentrations of three reagents to primarily disrupt cationic and anionic contributions, hydrogen bonding, or hydrophobic interactions to observe their contributions to the mesoscale assemblies. Depending on the variant, the addition of NaCl (0–200 mM), urea (0.02–3 M), and / or 1,6-hexanediol (1–20% w/v) in the ranges we tested prevented condensate formation *in vitro*, indicating that the observed homotypic interactions consisted of a mixture of noncovalent interactions (Figure S8–10).

**Figure 4.**
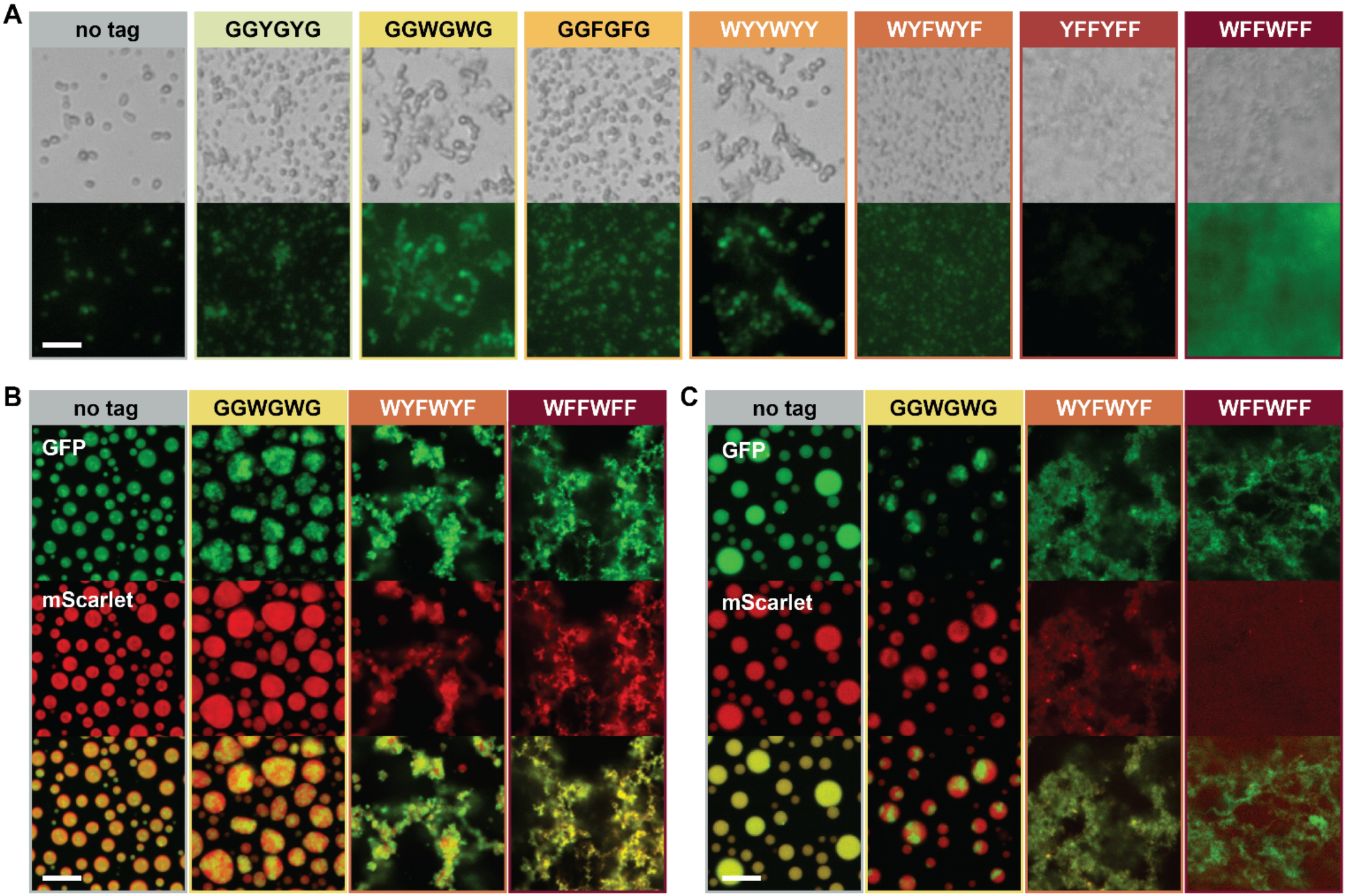
Formation of mesoscale assemblies through *in vitro* phase separation with aromatic and cationic tagged fluorescent proteins. Purified GFP variants were observed in a crowded 8% w/v PEG low salt buffer solution for all *in vitro* samples. **A)** Widefield fluorescence and brightfield microscopy images of the phase separated structures of aromatic GFP. More solid-like structures were observed for the variants with more aromatic residues. **B)** Confocal microscopy images of aromatic GFP with cationic mScarlet. **C)** Confocal microscopy images of aromatic GFP, cationic mScarlet, and RNA from torula yeast. Scale bars, 10 µm.

### Aromatic and positively charged proteins can form distinct condensed phases

Given the potential orthogonality of aromatic and electrostatic interactions, we hypothesized that aromatic tags could be used to design multiphase condensates, as a hierarchy of interaction strengths or crosslinking has been shown to lead to distinct phases within droplets.^4,17,18,32^ Since aromatic residues could participate both in sticky π-π and cation-π interactions, we next explored how the addition of a cationic tagged protein, with the potential for cation-π interactions, may alter condensate composition. We chose mScarlet-I with a +12 tag (GGSKKRKKRGGSKKRKKR), or cationic mScarlet, and mixed it with the panel of aromatic GFP variants at a 1:1 mass ratio followed by addition of a crowding agent (PEG, 8% w/v) to initiate phase separation and stabilize the droplets. Though cationic mScarlet alone phase separated in the presence of PEG, we similarly sought to study how the different aromatic GFP variants affected the composition of the resulting condensate droplets. No tag, GGFGFG, GGYGYG, and GGWGWG partitioned into the resulting condensates, though the aromatic tags led to large GFP rich regions within the droplets, indicating partial de-mixing (Figure 4B, Figure S11A). WYYWYY and WYFWYF seemed to form a GFP phase that clustered at the surface of the mScarlet condensates, indicative of de-mixing behavior of the two dense phases. For YFFYFF and WFFWFF, no distinct droplets were present and instead, both proteins were localized within the resulting aggregates, which were similar to those observed for the aromatic GFP alone. The distinct clustering of aromatic GFP in the presence of cationic mScarlet reflects the higher propensity for these sequences to form strong, kinetically trapped π-π interactions relative to cation-π interactions.

As a step toward a more physiologically relevant conditions, we then added RNA from torula yeast to observe if the presence of an anionic component would shift condensate structures with competing electrostatic interactions (Figure 4C, Figure S11B). We observed no obvious changes in the *in vitro* phase separation behavior of the individual aromatic GFPs with RNA (Figure S12). However, distinct differences were observed in the presence of both the aromatic GFPs and the cationic mScarlet. In the presence of RNA, the GGFGFG was uniformly distributed throughout the droplets similar to the mixing observed in the no tag control. There was no visible change in condensate structure for GGYGYG, and though GGWGWG exhibited the same distinct GFP clusters within the droplets, the exclusion of cationic mScarlet from the clusters was indicative of more complete de-mixing not seen in the samples without RNA. For WYFWYF, the addition of RNA led to collapsed aggregate structures with cationic mScarlet. Surprisingly, the YFFYFF and WFFWFF aggregates were not associated with cationic mScarlet, potentially due to aromatic tags preferentially interacting with RNA.^29^ Since electrostatic contributions alone do not capture the observed differences between the aromatic GFP and cationic mScarlet condensates with or without RNA, it appears that the nucleotide bases of the RNA may themselves contribute aromatic or hydrogen bonding interactions. With this simple three component mixture of aromatic GFP, a cationic protein and RNA, we showed that select short aromatic tags and the resulting balance of interaction strengths between components led to multiphase condensate structures *in vitro*.

Finally, with evidence of multiphase condensate formation driven by short peptide tags, we evaluated if these complex condensate architectures would also form in cells. To determine if aromatic tags could drive multiphase condensate formation in cells, the aromatic GFP variants were co-expressed with the cationic mScarlet *E. coli*. As expected for variants with bicistronic vectors, we saw reduced growth and GFP expression compared to single protein variants (Figure S4C), with decreased GFP production likely due to the downstream location of the GFP gene or slower maturation of the GFP (Figure S4D). Despite lower GFP expression, we still observed *in vivo* phase separation of the aromatic GFP. At all observed time points for the co-expressed strains, cationic mScarlet formed condensates at the poles as expected due to electrostatic interactions with bacterial RNA (Figure S13, S14). Surprisingly, condensates with aromatic GFP were observed earlier in the multi-protein strains compared to the single-protein strains. By 2.5 h post induction, we saw that GGWGWG had co-localized with the cationic mScarlet in condensates, while GFP with no tag remained homogeneously distributed throughout the cell. For WYFYWF and WFFWFF, the GFP formed bright green puncta within the broader cationic mScarlet condensate. By 24 h post induction, we observed that the WYFWYF and WFFWFF were selectively excluded from the mScarlet-rich regions within the cell, indicative of de-mixing of the condensates with GFP with these fully aromatic tags and the mScarlet-RNA condensates (Figure S14).

Given that these multiphase structures of aromatic GFP and cationic mScarlet were observed within *E. coli*, we then used super resolution by optical reassignment (SoRa) microscopy to better observe the GFP- or mScarlet-rich regions in the cytoplasm. With the enhanced spatial resolution, we observed striking GFP and mScarlet patterning. Colocalization was confirmed for GGWGWG tagged GFP and the cationic mScarlet whereas mScarlet was excluded from the GFP puncta for WFFWFF (Figure 5C, S15). Unlike for reported IDPs or cationic peptide tag, distinct features were observed for strains expressing these short aromatic tags, including irregular regions completely devoid of fluorescent protein as well as small fluorescent puncta throughout the cell. These could result from possible fiber or fractal gel formation, but would require additional characterization beyond the scope of this work. With super resolution microscopy, we confirmed that the aromatic GFP and cationic mScarlet de-mixed in the cytoplasm at the lower protein concentrations present at 2.5 h post induction. While multiphasic structures reported to date have required intrinsically disordered polypeptides with lengths comparable to globular proteins themselves,^18^ we demonstrated that a minimal sequence of six aromatic residues provided a sufficiently strong, distinct set of interactions that led to multiphase condensate structures within *E. coli*.

**Figure 5.**
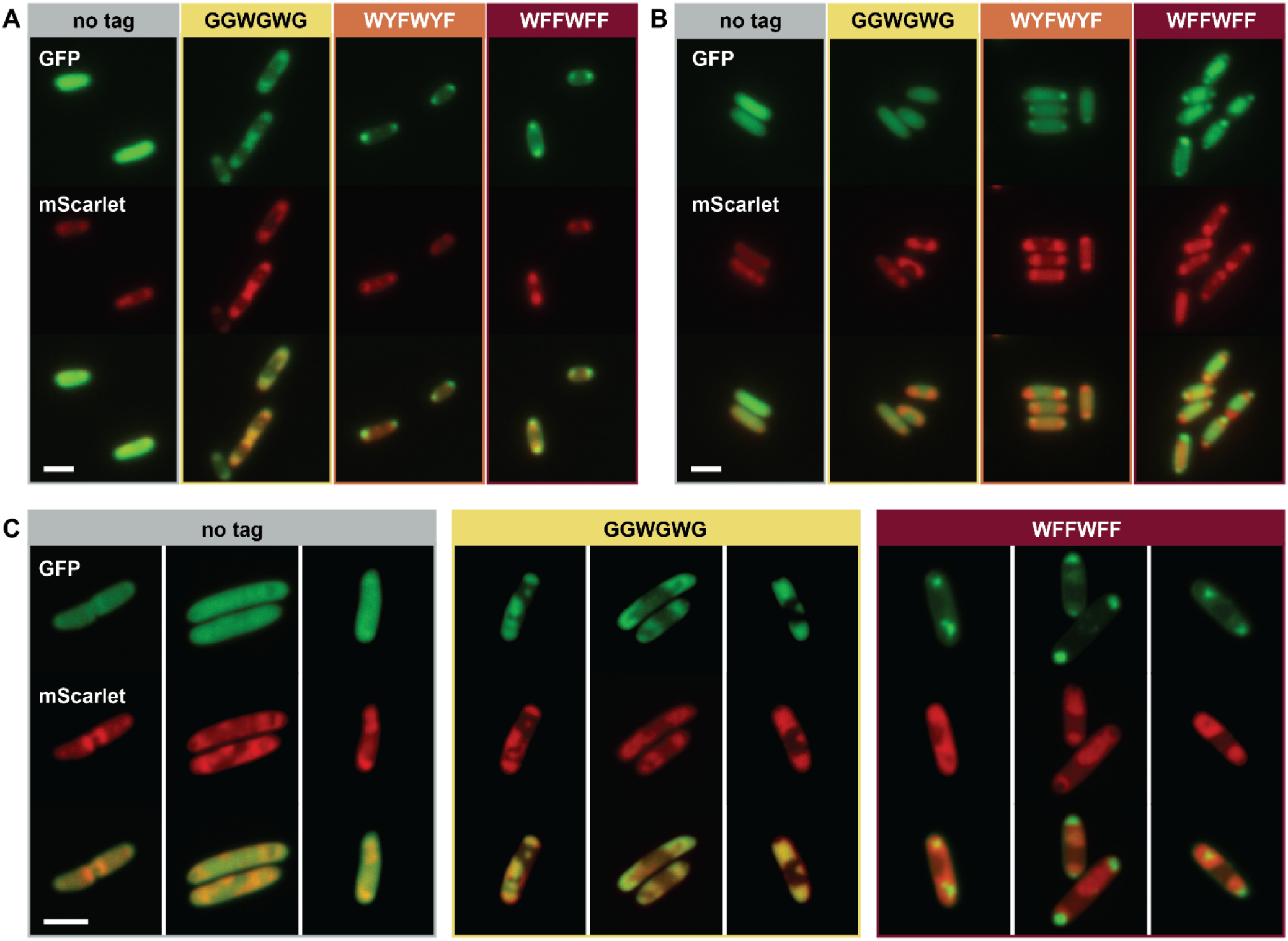
Formation of multiphase condensates in *E coli* co-expressing aromatic tagged GFP and cationic tagged mScarlet. Representative widefield fluorescence microscopy images of *E. coli* co-expressing aromatic GFP and cationic mScarlet at **A)** 2.5 h and **B)** 24 h post induction. Aromatic tag identity determined condensate composition, ranging from colocalization of the two proteins to multiphase structures within *E. coli*. **C)** Select images of *E. coli* 2.5 h post induction captured using super resolution by optical reassignment (SoRa) microscopy to observe condensate patterning within the cell. Scale bars, 2 µm.

## Conclusion

In this work, we developed new peptide tags that promote phase separation of globular proteins using aromatic residues, given the prevalence of aromatic residues in driving phase separation in both natural and synthetic systems.^8,10,13,33^ This expands upon our prior work that showed short cationic peptides could promote phase separation of globular proteins within *E. coli* and that amino acid identity and charge patterning were tunable features that affected the size and partitioning of the globular protein. We explored the application of short aromatic tags to facilitate condensate formation and enable multiphase structures with complementary electrostatic-driven condensates. We showed that tags with two to six aromatic acids of varying identities formed condensed structures in *E. coli* and showed how aromatic amino acid identity affected the propensity for condensate formation. An aromatic tag with two tryptophan substitutions partitioned GFP to similar levels as an aromatic tag consisting of two tryptophan and four tyrosine residues, indicating the importance of tryptophan relative to tyrosine. We then evaluated the impact of aromatic amino acids on the dynamic properties of the condensates and saw that the number of phenylalanine substitutions in the tag was inversely related to the mobility of the protein in a condensate *in vivo*. The mesoscale structures formed from these aromatic tagged GFP were characterized in a simplified, crowded buffer system and we found that fully substituted tags led to aggregate formation. Finally, we created multiphase condensates by introducing orthogonal interactions from biomacromolecules like cationic tagged mScarlet and anionic RNA. Select aromatic tags led to de-mixing of the GFP and mScarlet to form multiphase condensates both *in vitro* and *in vivo*.

We were initially guided by the question of whether a short aromatic tag could promote phase separation of a globular protein within *E. coli*, which then led to a deeper exploration of how aromatic tags contributed to condensate properties. Through this work, we showed that aromatic residues provided another avenue for design of condensates via only a few concentrated residues. While the panel of aromatic tags explored here span a limited design space constrained to either two or six aromatic residue substitutions to a hexapeptide tag, we established that there is a delicate balance between aromatic amino acid quantity and identity that can be altered to modulate condensate properties. Our observations, comparing within the double substituted and fully aromatic tags, further highlight that the contributions of the phenol, indole, and phenyl groups beyond their aromaticity at the individual residue level are important determinants of condensate properties. Prior work has established the importance of the phenol group in the phase separation of FUS proteins,^8^ and more specifically, that the contributions as a hydrogen bond donor is a key factor.^34^ While our study only uses binary identification of condensate formation or qualitative observations of condensate structure, we also observed that the double substituted tyrosine tag, GGYGYG had a higher propensity than GGFGFG for *in vivo* phase separation. When compared to the fully aromatic, diphenylalanine substituted tags, tyrosine residues were critical for maintaining the dynamic, liquid-like nature of the condensates, likely preventing fibril formation.^17^ Given that we used artificial peptides tags, we also explored the contributions of tryptophan and observed its outsized impact on phase separation *in vivo*.

We then explored if these aromatic residues were capable of introducing hierarchical interactions to form multiphase structures. Using the same panel of aromatic GFPs, we tested how short aromatic tags modified the interplay between electrostatic interactions and hydrogen bonding both in a simple buffer system and within the crowded cellular environment. Tuning the six residue sequence changed the balance between these interactions and directly impacted condensate structure, leading to multiphase structures in a select set of variants in the presence of cationic proteins and RNA. This work establishes that a minimal design of short aromatic tags appended to a model fluorescent protein can lead to observable condensates of varying structures and sets the groundwork to systematically elucidate the contributing interactions of each amino acid beyond π-π stacking, the impact of aromatic residue patterning, and how aromatic residues contribute to aging of condensates. Based on the results presented herein, we believe that adding short peptide tags offers a versatile approach to engineer interactions between proteins and existing phase separated organelles or to create simple condensates *de novo*.

## Acknowledgements

This work was supported by grants from the National Science Foundation (NSF), National Institutes of Health (NIH), and the Blavatnik Fund for Engineering Innovations in Health. NIH funding was provided under award number R35GM138378 and supported R.S.F., H.B., and A.C.O. This work was also supported by the National Science Foundation Graduate Research Fellowship (N.R.L.) under Grant No. DGE 2437839. Any opinions, findings, and conclusions or recommendations expressed in this material are those of the author and do not necessarily reflect the views of the funders. We would like to thank Zuckerman Institute’s Cellular Imaging platform for instrument use and Humberto Ibarra Avila for their technical guidance.

## Supporting Information

The supplementary information includes methods, additional data, including amino acid sequences, growth curves, SDS-PAGE images, microscopy images, and LC/MS spectra.

## TOC Graphic

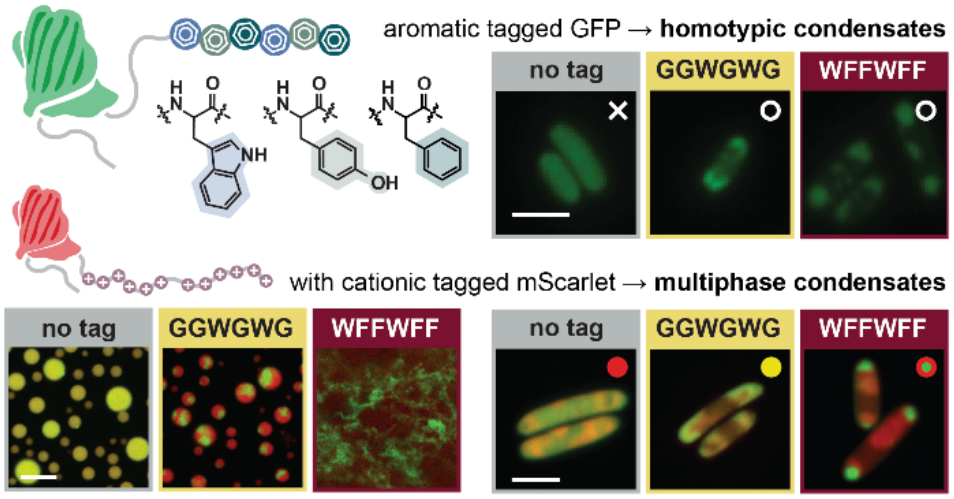

