## Supporting Information for "Short aromatic peptides facilitate multiphase condensates in *E. coli*"


*Supplementary Information*


[1] Department of Chemical Engineering, Columbia University, New York, NY 10027
[†] Equal contribution
* Corresponding author: aco2134@columbia.edu


#### Contents



**Methods** ... 2

**Table S1 |** Hydropathy scores for aromatic tags[7] ... 5
**Table S2 |** Primers for restriction ligation cloning of GFP with aromatic tags ... 5
**Table S3 |** Primers for HiFi assembly of mScarlet-GFP bicistronic plasmids ... 5

**Figure S1 |** *E. coli* expressing GFP with aromatic tags or mScarlet with a cationic tag over time ... 6
**Figure S2 |** Example of image processing workflow for quantification of cells with condensates ... 7
**Figure S3 |** Cell and condensate properties of *E. coli* expressing single protein variants ... 8
**Figure S5 |** *E. coli* expressing GFP with aromatic tags stained with SYTO 64 ... 10
**Figure S6 |** SDS-PAGE analysis of purified aromatic tagged GFP and cationic tagged mScarlet ... 11
**Figure S7 |** LC-MS spectra for purified aromatic tagged GFP ... 12
**Figure S8 |** Salt tolerance of *in vitro* condensates of aromatic tagged GFP ... 13
**Figure S9 |** *In vitro* condensates of aromatic tagged GFP with urea ... 14
**Figure S10 |** *In vitro* condensates of aromatic tagged GFP with 1,6-hexanediol ... 15
**Figure S11 |** Condensed phases of all aromatic tagged GFP with cationic mScarlet and RNA through *in vitro* phase separation ... 16
**Figure S12 |** Interactions of aromatic tagged GFP with RNA ... 17
**Figure S13 |** Co-expression of GFP with aromatic tags and mScarlet with a cationic tag in *E. coli 2*.5 h post induction ... 18
**Figure S14 |** Co-expression of GFP with aromatic tags and mScarlet with a cationic tag in *E. coli* at longer times post induction ... 19
**Figure S15 |** Line scan analysis of select *E. coli* variants co-expressing aromatic tagged GFP and cationic tagged mScarlet ... 20

**References** ... 21

### Methods

**Primer Design and Plasmid Construction.** Single protein constructs containing aromatic, non-charged peptide sequences and neutral GFP (GFP(0), a variant of superfolder GFP with E16R, I138R, D207R, N222K, L246R mutations)[1] were designed and prepared by standard restriction ligation cloning. All variants had a 6xHis at the N-terminus for protein purification via affinity chromatography and primers were designed to insert short tags (GGYGYG, GGWGWG, GGFGFG, WYYWYY, WYFWYF, YFFYFF, or WFFWFF) on the C-terminus of GFP(0) (Table S2). The forward primer (5' end) included a NcoI recognition site and the reverse primer (3' end) included a the bases that encode for the aromatic peptide sequence and a XhoI recognition site. All genes were amplified using a common forward primer. Primers were ordered from Integrated DNA Technologies and resuspended in Milli-Q water at a concentration of 100 µM for storage. PCR reactions to amplify the gene constructs with the respective aromatic tags were conducted following the New England Biolabs (NEB) Phusion™ polymerase protocol (NEB M0530L). The PCR amplified gene inserts analyzed using analytical gel electrophoresis, digested with the DpnI restriction enzyme (NEB R0176S) to remove the DNA template and purified using the QIAquick PCR cleanup kit (Qiagen 28106). All gene inserts and the plasmid backbone were then digested using NcoI-HF and XhoI restriction enzymes (NEB R3193S, R0146S). The plasmid backbone was extracted from a 1% agarose gel with the QIAquick gel extraction kit (Qiagen 28704). T4 DNA ligase was used to ligate the DNA fragments, with ligation reactions run with a 3:1 insert-to-vector molar ratio (NEB M0202M). After completing the ligation reaction, ligated DNA was transformed into NEB5α competent cells (NEB C2987H). All plasmids were verified using Sanger sequencing (Azenta), then transformed into NiCo21(DE3) competent cells or NiCo21(DE3) competent cells with a genomically integrated mScarletI-tagged 50S ribosomal protein L9 (bL9-mScarlet, encoded by *rplI*) with Kan resistance.[2] Overnight cultures prepared from a single colony were stored as glycerol stocks.

For bicistronic plasmid construction through HiFi assembly, primers were designed to add a 20 bp overhang on the 5’ end and a second ribosome binding site (RBS) and an 18 bp overhang on the 3’ end of the mScarlet-tag2 gene (Addgene Plasmid #194625) (Table S3).[3] The mScarlet gene insert was analyzed with gel electrophoresis, digested with DpnI, and purified using Qiagen’s PCR cleanup kit. Single protein plasmids for the aromatic GFP variants were digested with NcoI-HF restriction enzyme and mixed with the purified gene fragment at a 1:2 vector:insert ratio and assembled using the HiFi Assembly Master Mix (NEB E2621L) following the manufacturer’s protocol at a reduced volume of 10 µL per reaction. Plasmids were transformed into NEB5α competent cells, verified using long-read sequencing (Azenta), then transformed into NiCo21(DE3) competent cells. Overnight cultures prepared from a single colony were stored as glycerol stocks.

**Protein Expression and Purification.** For aromatic GFP and mScarletI-tag2, starter cultures were grown from a single colony in 5 mL of LB with 100 µg/mL ampicillin overnight at 37 °C with shaking. After 16–20 h, the 5 mL cultures were used to inoculate 1 L of LB supplemented with 100 µg/mL ampicillin. These cultures were grown at 37 °C with shaking until the optical density at 600 nm (OD600) was approximately 0.8. Cells were then induced with 1 mM isopropyl β-D-1-thiogalactopyranoside (IPTG) and grown at 25 °C for another 16–24 h. Cells were collected via centrifugation at 4,000 rpm for 10 min. The supernatant was discarded and cell pellets were transferred to 50 mL tubes. Given the propensity for aggregation of GFP with aromatic tags, cell pellets from 1 L culture were divided in half and each resuspended in ~30 mL lysis buffer (50 mM $NaH_2PO_4$, 300 mM NaCl, pH 8.0). Cell pellets were then either frozen at -80 °C or purified immediately. Cells with RNase A (~10 µg/mL) and DNase (~10 µg/mL) were lysed by sonication using microtip (1/16”) with a maximum 40% amplitude for total elapsed time of 30 min with pulses of 2 s on / 4 s off. The lysed cells were then centrifuged at 10,000 rpm for 30 min at 4 °C in a fixed-angle rotor. The soluble protein fraction was collected and purified using affinity chromatography with a 25 mL nickel nitrilotriacetic acid (Ni-NTA) column (HisPure, Thermo Fisher 88222), where weakly bound proteins were removed with 20 CV of wash buffer (50 mM $NaH_2PO_4$, 300 mM NaCl, and 35 mM imidazole, pH 8.0). GFP variants were collected in fractions with elution buffer (50 mM $NaH_2PO_4$, 300 mM NaCl, and 250 mM imidazole, pH 8.0), and the visibly colored fractions were analyzed via SDS-PAGE with NuPAGE LDS loading dye (Invitrogen, NP0007) on a Bolt-Tris gel (Invitrogen, NW04125BOX) and Coomassie Blue stain to confirm protein presence and purity. For GFP, protein stocks in elution buffer were then aliquoted and frozen at -80 °C. For mScarletI-tag2, protein stocks were dialyzed into 10 mM tris with Spectra/Por 3.5 kDa MWCO dialysis tubing (Spectrum 132724) then aliquoted and frozen at -80 °C. GFP aliquots were defrosted and dialyzed into low salt buffer prior to imaging. GFP variants were also confirmed via LC-MS (Figure S7). Protein concentrations were determined using absorbance at 488 nm, $\varepsilon$ = 83,300 $M^{-1}$ $cm^{-1}$, for all GFP variants and absorbance at 569 nm, $\varepsilon$ = 104,000 $M^{-1}$ $cm^{-1}$ for mScarletI-tag2.[4,5]

***E.coli* Growth for Imaging.** For all imaging of *E. coli*, 5 mL overnight cultures in LB supplemented with 100 µg/mL ampicillin were grown directly from the glycerol stock or from a single colony selected from an LB-agar plate. The cell cultures (Falcon 352006) were grown overnight at 37 °C with shaking at 250 rpm. The saturated cell cultures were back diluted to an OD600 of 0.1 in 5 mL LB with ampicillin and grown for another 2–3 h until an OD600 of 0.6 was reached, then induced with 1 mM IPTG. After induction, cells were grown at 37 °C with shaking at 250 rpm until the timepoint of interest was reached. For the cultures expressing fluorescent ribosomal protein, LB was supplemented with 100 µg/mL ampicillin and 50 µg/mL kanamycin. Agarose pads were used for imaging *E. coli* cells in a single plane, using a 1% w/v agarose (ThermoScientific R0491) solution in Milli-Q water. To create the pads, 50 µL of the warm agarose solution was pipetted onto microscope slides (Globe Scientific 1301). A 22x22 mm coverslip (Electron Microscopy Sciences, 72200-10) was then placed on top of the agarose, then gently removed. Pads were allowed to further dry for 5−10 minutes. 1.5−3 µL of cell culture was pipetted onto the agarose pad, and the coverslip was replaced and sealed to the slide with clear nail polish. Cells were imaged within an hour of slide preparation.

***In vitro* Sample Preparation.** *In vitro* samples were prepared in a tissue culture-treated polystyrene 384-well plates treated with a 1% w/v Pluronic F-127 solution (Sigma Aldrich, P2443). Aromatic GFPs were buffer exchanged into 10 mM tris, pH 7.4 at room temperature using Spectra/Por 3.5 kDa MWCO dialysis tubing (Spectrum 132720) every 2 h into a series of three 4 L buffer solutions, then quantified using absorbance at 488 nm. Samples with a total volume of 50 µL were prepared with a mixing order of 10 mM tris buffer, aromatic GFP, then RNA from torula yeast (Sigma Aldrich R6625) and / or cationic mScarlet if used, followed by salt and PEG (average $M_n$ = 6000, Aldrich Chemistry 81260).

**Widefield Fluorescence Microscopy.** Imaging of condensate formation in *E. coli* over time and single channel imaging of *in vitro* condensates were done on an EVOS FL Auto 2 microscope (Invitrogen) with an 100x/1.40 NA oil immersion objective (Olympus) for bacteria samples and 60x/0.75 NA objective lens (Plan Fluor) for the *in vitro* GFP condensates. For *E. coli* microscopy, three biological replicates were performed for each cell strain. For *in vitro* GFP condensates, 50 µL samples were prepared and well mixed, then imaged after 16 h. Images were acquired with a CCD camera with illumination from the EVOS GFP light cube (AMEP4651, $\lambda_{ex}$ = 470/22 nm, $\lambda_{em}$ = 510/42 nm) and Texas Red (AMEP4655, $\lambda_{ex}$ = 585/29 nm, $\lambda_{em}$ = 624/40 nm) light cube. ImageJ was used to process the images.

**Image Analysis.** Fluorescence microscopy images were preprocessed using Fiji (2.18.0). Frames for each biological replicate, variant, and time point were compiled into an image stack and were subjected to a rolling ball background subtraction with a 100 pixel radius. Each replicate stack was then individually thresholded in MicrobeJ (5.13p) using the Li method, then identified by fit shape using rod-shaped specifications as follows: area = 2–10 $µm^2$ , length = 1.5−10 µm, width = 0−1.5 µm, circularity = 0−0.85, curvature = 0−0.2, sinuosity = 0− max, angularity = 0−max, solidity = 0−max, and intensity = 100−max. Cell attributes and images were then exported for further analysis in MATLAB using a script previously described and publicly available on GitHub (https://github.com/Obermeyer-Group).[6] Briefly, pixels with a lower intensity than that of the minimum value of the cell’s contour were removed. The average intensity of three 3x3 pixel regions along the cell’s median were sampled. The lowest of these regions was taken as the baseline intensity of the cell. If a cell contained a region of at least 5 adjacent pixels, with intensities 20% above the baseline average, this region was identified as a condensate and the cell considered a condensate containing cell.

**Fluorescence Recovery After Photobleaching (FRAP).** FRAP experiments were performed using an inverted A1R laser scanning confocal microscope (Nikon) with a ×60/1.4 NA Plan Apo oil objective (Nikon) and Perfect Focus System 4 to minimize focus drift. An area with a diameter of 0.2 µm was bleached with the 488 nm line from a LU-

NV solid-state laser system (Nikon). Subsequent recovery was imaged using the same line and collected with a 405/488/561/640 dichroic and 525/50 nm emission filter. Correction for photobleaching was performed in ImageJ and then the intensity traces were exported. Each trace was an average of at least 11 cells, collected across three independent experiments. Recovery curves were then fit to a single exponential function below using GraphPad.

$$Y = Y_M - (Y_M - Y_0) * e^{-kz}$$

**Confocal Microscopy.** Multi-channel fluorescence imaging of the mScarlet-*rplI* bacteria and *in vitro* multiphase condensates was conducted using an inverted A1R laser scanning confocal microscope (Nikon) with a 60x/1.4 NA Plan Apo oil objective (Nikon) and Perfect Focus System 4 to minimize focus drift. GFP was excited with the 488 nm line and SYTO64 and mScarlet with the 561 line from a LU-NV solid-state laser system (Nikon) and collected with a 405/488/561/640 dichroic and 525/50 nm or 595/50 nm emission filters respectively. Images were acquired with a DU4 detector unit controlled using Nikon Elements AR software.

**Super Resolution by Optical Reassignment Microscopy (SoRA).** Multi-channel fluorescence imaging of the no tag, GGWGWG, and WFFWFF expressing strains co-expressing mScarlet-tag2 was conducted using an inverted SoRa W1 Yokogawa spinning disk confocal microscope with a 63x/1.46 NA Alpha Plan-Apochromat objective with an intermediate 4x magnification. GFP was excited with the 488 nm line and mScarlet with the 561 nm line and collected with 525/50 nm or 595/45 nm emission filters respectively. Images were acquired with a sCMOS camera using 3i SlideBook software.

**Liquid Chromatography Mass Spectroscopy (LC-MS).** Samples ranging from 0.1−0.5 mg/mL of GFP were diluted and dialyzed into MilliQ water then filtered using a 0.22 µm PES membrane. LCMS analysis was carried out on a Agilent LC-1260/MS-6230 with a Dual-ESI ion source system using a POROSHELL 300 Extend-C18 column (Agilent 671750-902). Water and acetonitrile were used for mobile phase A and B, respectively, both of LCMS-grade quality with 0.1% formic acid. Following a 5 µL sample injection, an isocratic solvent ratio method was used with the following steps with a 0.4 mL/min flow rate: 3% B at 0 min, 3% B at 1 min, 90% B at 5 min, 90%B at 6 min, returning to 3% B at 7 min with 1 min post-time. ESI was performed using Agilent’s Jet Stream thermal gradient focusing source in positive ion mode with the following parameters: 290 °C gas temp, 9 L/min drying gas, 20 psi nebulizer, 400 °C sheath gas temp, 12 L/min sheath gas flow, and a 5 kV capillary voltage and 2 kV nozzle voltage. Protein molecular weights were deconvoluted using the Agilent MassHunter BioConfirm Software 11.0.

**Table S1 |** Hydropathy scores for aromatic tags[7]

| Tag | Peptide GRAVY Score |
| --- | ---: |
| GGYGYG | -0.700 |
| GGWGWG | -0.567 |
| GGFGFG | 0.667 |
| WYYWYY | -1.167 |
| WYFWYF | 0.200 |
| YFFYFF | 1.433 |
| WFFWFF | 1.567 |

**Table S2 |** Primers for restriction ligation cloning of GFP with aromatic tags

| Gene | 5’ primer (5’ to 3’) |
| --- | --- |
| GFP(0) | GATATACCATGGGTCATCACCACCACC |
| **Gene** | **3’ primer (5’ to 3’)** |
| GFP(0)-GGYGYG | CTGAGCTCGAGTTATTATCCGTAGCCGTATCCTCCCTTGTAGCGTTCGTCCATTC |
| GFP(0)-GGWGWG | CTGAGCTCGAGTTATTAGCCCCACCCCCAGCCCCCCTTGTAGCGTTCGTCCATTC |
| GFP(0)-GGFGFG | CTGAGCTCGAGTTATTAACCAAATCCGAATCCTCCCTTGTAGCGTTCGTCCATTC |
| GFP(0)-WYYWYY | CTGAGCTCGAGTTATTAGTAGTACCAGTAATACCACTTGTAGCGTTCGTCCATTC |
| GFP(0)-WYFWYF | CTGAGCTCGAGTTATTAAAAGTACCAGAAGTACCACTTGTAGCGTTCGTCCATTC |
| GFP(0)-YFFYFF | CTGAGCTCGAGTTATTAGAAGAAATAGAAGAAATACTTGTAGCGTTCGTCCATTC |
| GFP(0)-WFFWFF | CTGAGCTCGAGTTATTAGAAAAACCAGAAGAACCACTTGTAGCGTTCGTCCATTC |

blue = restriction site; yellow = aromatic peptide sequence

**Table S3 |** Primers for HiFi assembly of mScarlet-GFP bicistronic plasmids

| Gene | 5’ primer (5’ to 3’) |
| --- | --- |
| mScarletI-tag2 | CTTTAAGAAGGAGATATACCATGGGTCATCACCACCACCATC |
| **Gene** | **3’ primer (5’ to 3’)** |
| mScarletI-tag2 | GTGGTGGTGATGACCCATATGTATATCTCCTTCTTAAAGTTAATTAACGCTTCTTACGCT |

blue = restriction site; green = cationic peptide partial sequence; underlined = second RBS site

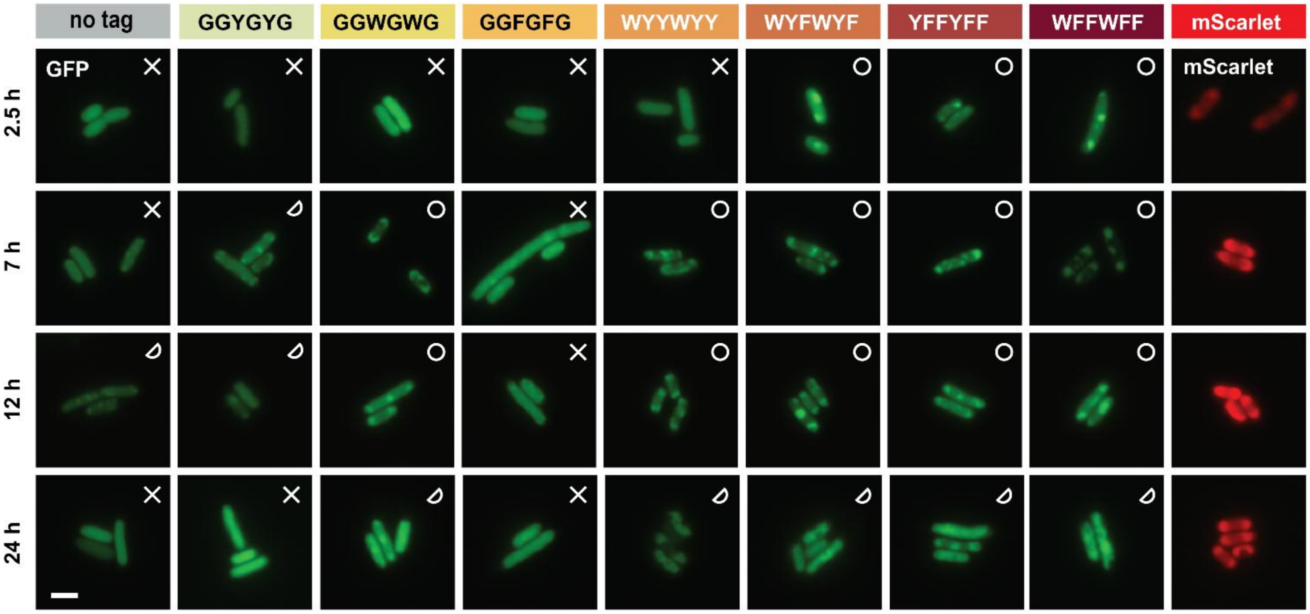


**Figure S1 *E. coli* expressing GFP with aromatic tags or mScarlet with a cationic tag over time.** Widefield microscopy images of *E. coli* at 2.5, 7, 12, and 24 h post induction for single protein expression. Circles indicate distinct condensate formation within *E. coli*, semicircles indicate inconsistent or moderate condensate formation, and × indicates homogeneous protein distribution throughout the cell. Images for the 7 h post induction time point appear in the main text in Figure 1C. Scale bar, 2 µm.

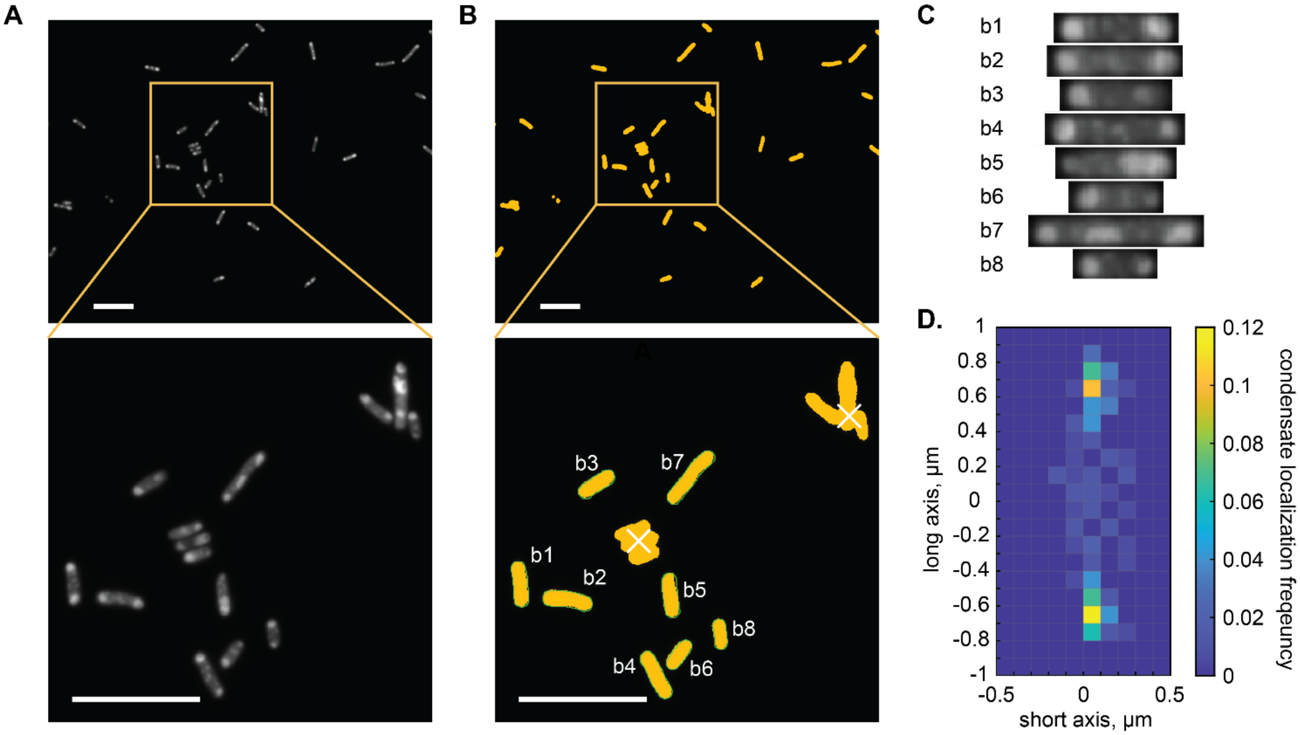



**Figure S2 | Example of image processing workflow for quantification of cells with condensates. A)** Single frame from one biological replicate of GFP(0)-WFFWFF at 7 h post induction captured using a widefield fluorescence microscope. **B)** Thresholding and segmentation of the green channel identifying possible bacteria highlighted in yellow. Cells outlined in green met the shape specifications and those with white x were removed as they failed to meet the specifications for an independent *E. coli* cell. **C)** Cropped images of the isolated individual bacteria that met the classification parameters. **D)** Condensate localization probability density histogram for the $n = 8$ identified cells normalized to a 2 x 1 µm array, calculated using MATLAB code.[6] Scale bars, 5 µm.

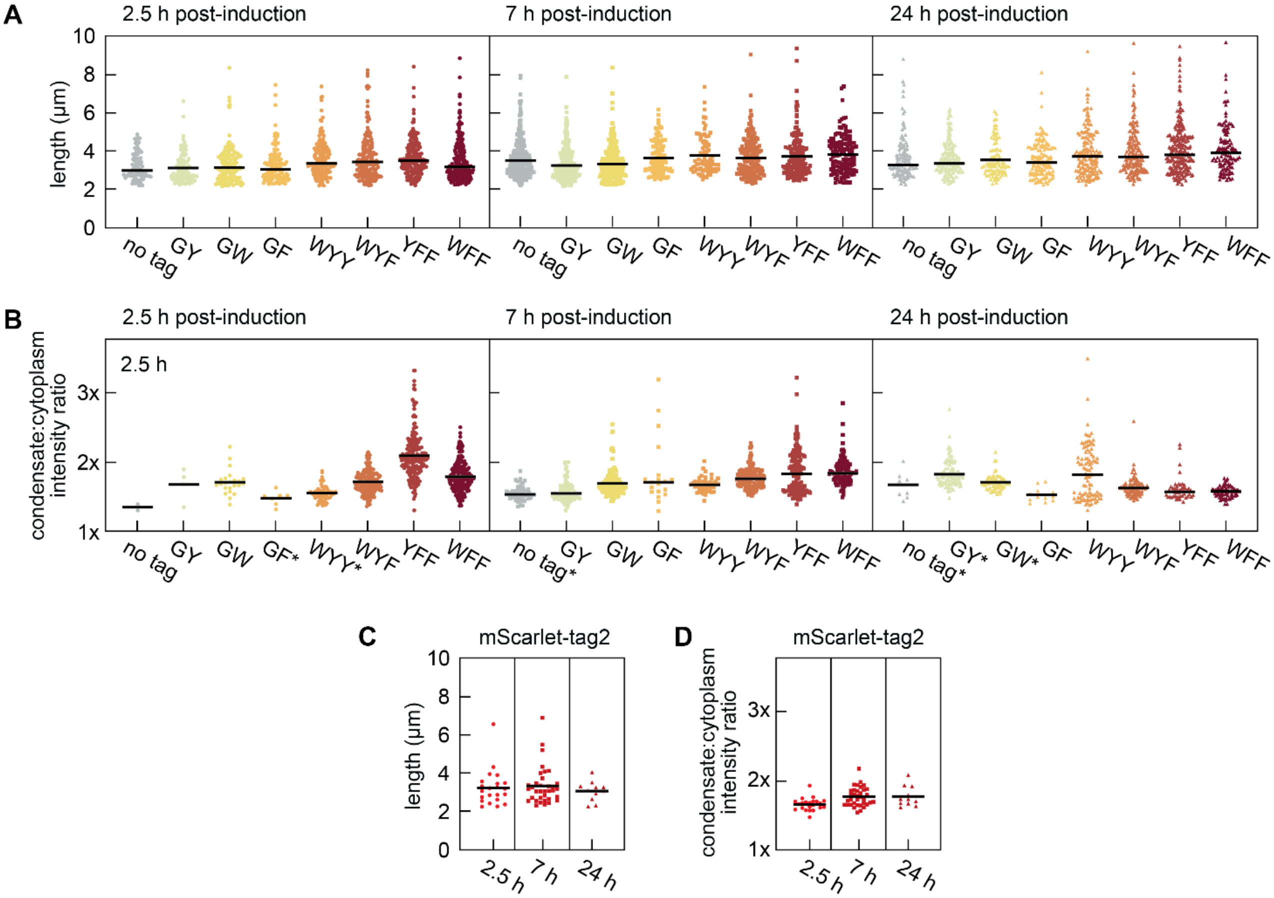


**Figure S3 | Cell and condensate properties of *E. coli* expressing single protein variants. A)** Cell length of *E. coli* variants expressing aromatic tagged GFP identified by MicrobeJ following segmentation of cell populations at 2.5 h (●), 7 h (■) and 24 h (▲) post induction. Each time point combines the identified bacteria from 3 biological replicates per variant totaling at least n=70 cells. **B)** Average condensate to cytoplasm intensity ratios calculated for cells with GFP condensates using MATLAB code.[6] Variants labeled with an asterisk (*) indicate that over 75% of the condensate-forming cells are from one biological replicate. **C)** Cell length and **D)** average condensate to cytoplasm intensity ratios of *E. coli* variants expression of cationic tagged mScarlet identified using the same process. Each point represents a individual segmented cell and black bars represent the mean cell length across all three replicates for the given variant.

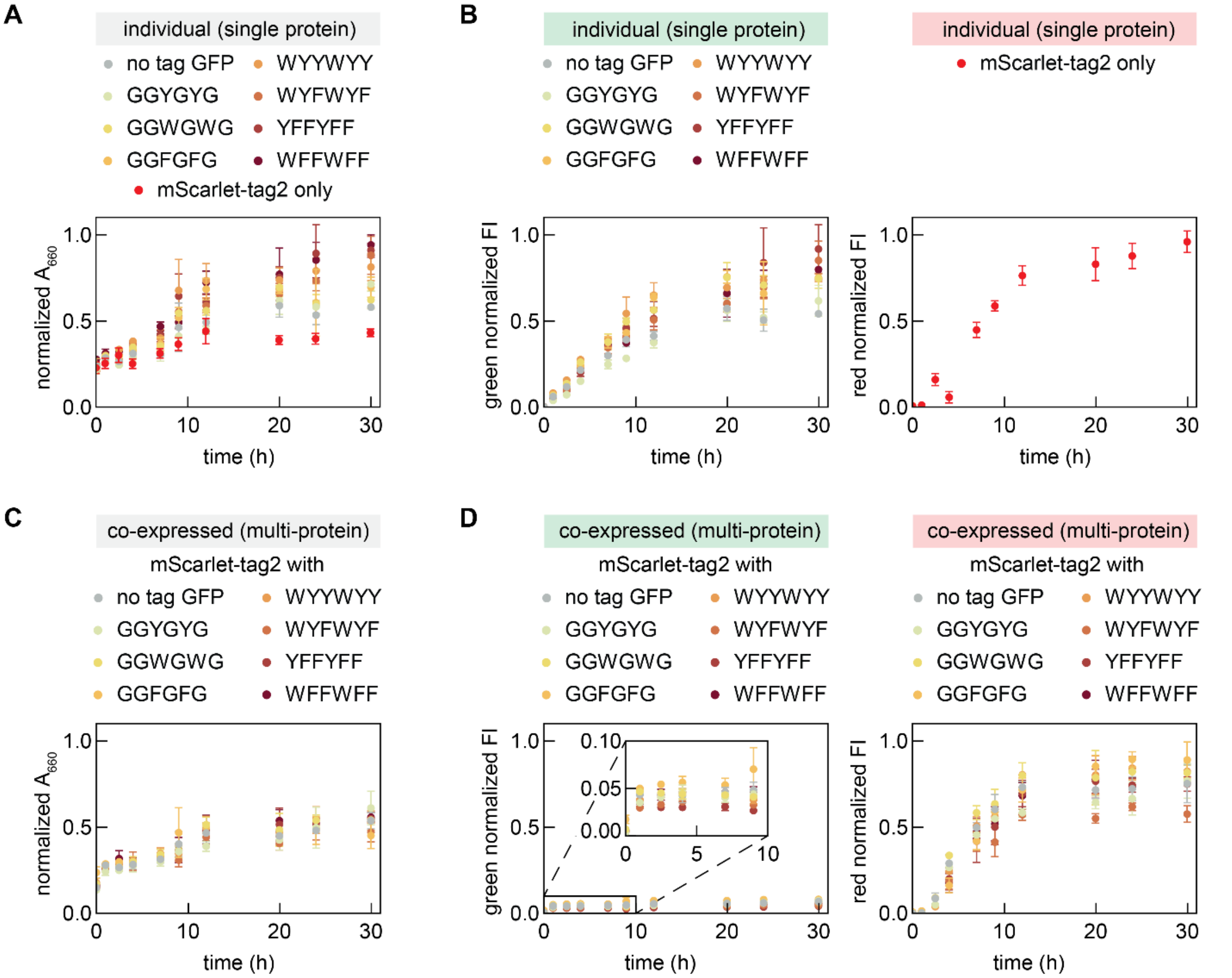


**Figure S4 | Cell growth and protein expression of single protein and multi-protein expression of GFP and mScarlet in *E. coli.*** Normalized **A)** absorbance and **B)** green or red fluorescence intensity (FI) values for single protein expression of the GFP with aromatic tags and cationic mScarlet-I indicated similar rates of growth and expression. Normalized **C)** absorbance and **D)** green and red fluorescence intensity values for the co-expression of cationic tagged mScarlet-I with aromatic tagged GFP indicated slower growth and lowered GFP production. All absorbance ($A_{660}$ to minimize fluorescence interference) and fluorescence intensity were normalized to the maximum recorded value across all strains and replicates. $A_{660}$ values were normalized to the second replicate of single protein GFP-WFFWFF at 30 h post induction. Green fluorescence intensity were normalized to the third replicate of single protein GFP-YFFYFF at 30 h post induction. Red fluorescence intensity values were normalized to the first replicate of the single protein mScarletI-tag2 at 30 h post induction. Data points and bars represent the mean ± standard deviation of three biological replicates (n = 3).

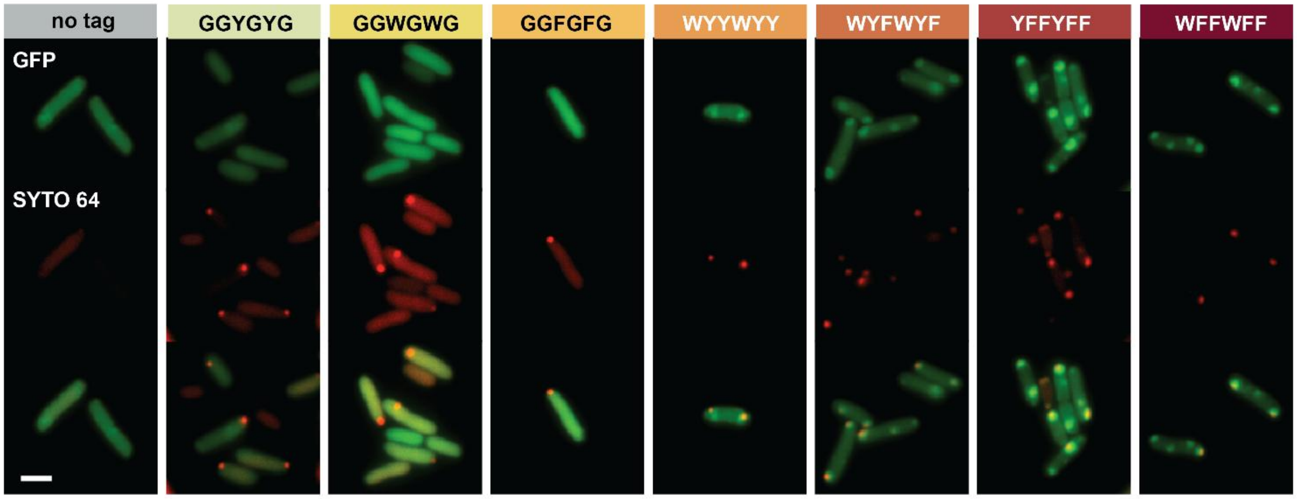


**Figure S5 | *E. coli* expressing GFP with aromatic tags stained with SYTO 64.** At 7 h post induction, cells were collected and incubated with SYTO 64, a nucleic acid stain. Widefield fluorescence microscopy was then used to image all variants and the SYTO 64 was visualized with the red channel. For the variants with partitioned aromatic GFP, the bright red puncta indicative were observed within the condensates with partitioned GFP. Scale bar, 2 μm.

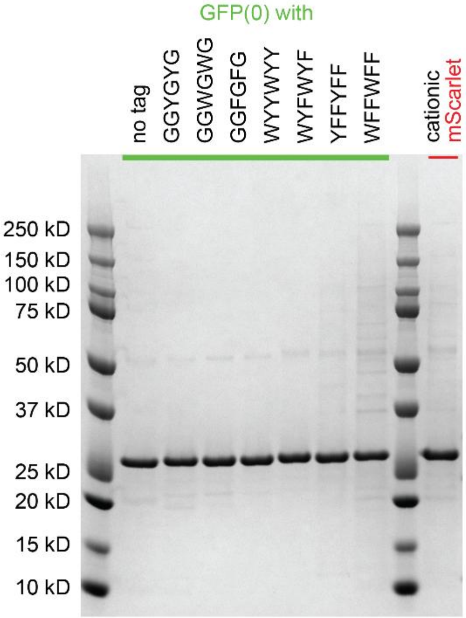


**Figure S6 | SDS-PAGE analysis of purified aromatic tagged GFP and cationic tagged mScarlet.** Protein stock solutions stored at -20 °C were diluted to ~0.1 mg/mL and run on a 4-12% bis-tris gel with NuPAGE LDS loading buffer, then stained with Coomassie Blue. For expected protein masses, reference Table S2.

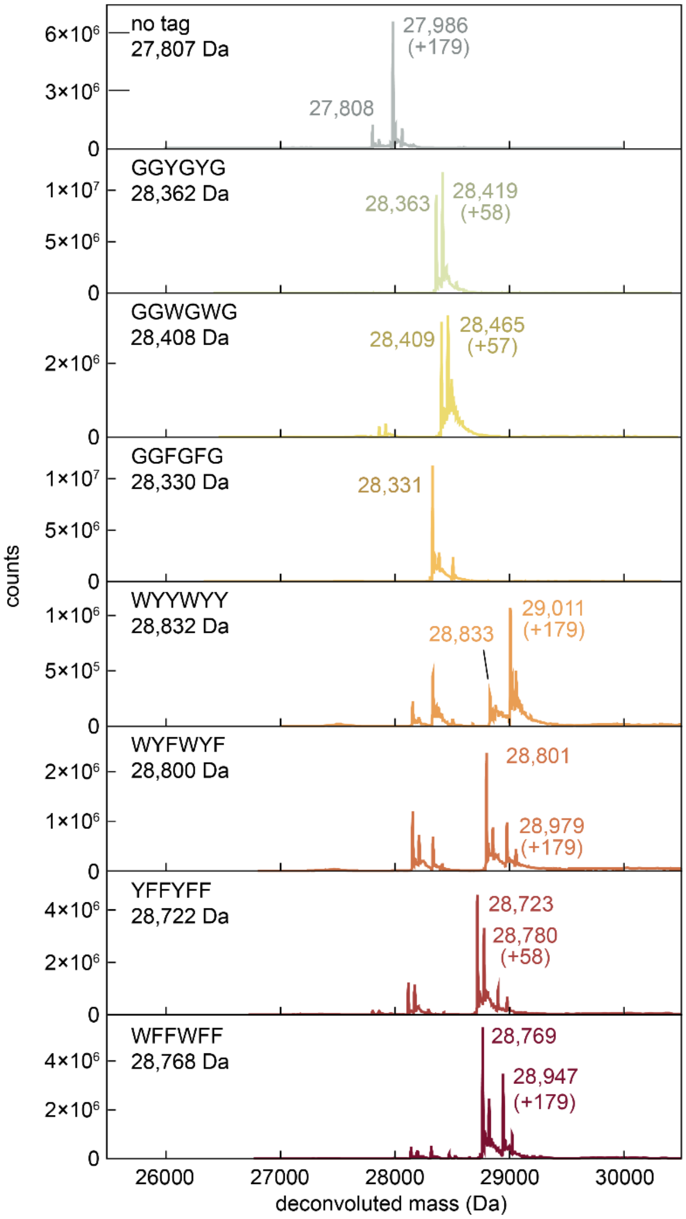


**Figure S7 | LC-MS spectra for purified aromatic tagged GFP.** Samples were dialyzed into Milli-Q water and measured on positive mode using a $H_2O$/acetonitrile gradient and a C18 column, then deconvoluted using the Agilent BioConfirm software. Expected masses (top left mass, black) are calculated accounting for the cleavage of the starting methionine (-149 Da) and loss of water (-18 Da) and oxidation (-2 Da) due to chromophore maturation.[8] Mass differences of around +178 Da can be attributed to post-translational modification of His tags in *E. coli*,[9] and mass differences of around +58 are possible ionization artifacts. Peaks between 28.0 kDa and 28.3 kDa are likely aromatic GFP with varying levels of tag proteolysis.

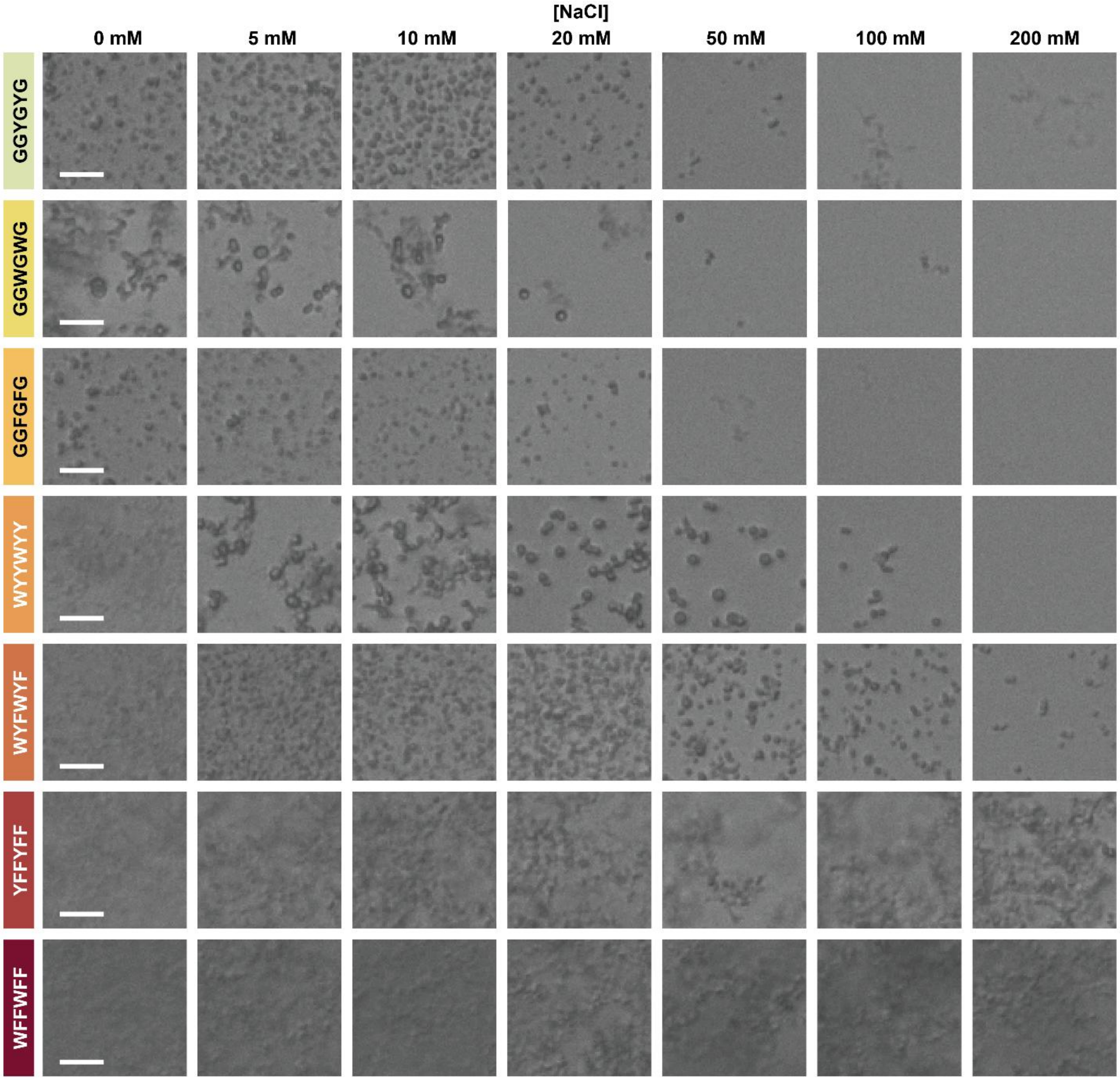


**Figure S8 | Salt tolerance of *in vitro* condensates of aromatic tagged GFP.** Aromatic GFP with 8 w/v% PEG in 10 mM tris buffer was mixed with increasing concentrations of NaCl and imaged using widefield brightfield microscopy. For the liquid-like droplets, which were observed in all variants except for the hexapeptide tags with double FF substitutions (YFF, WFF), the addition of salt was observed to dissolve the droplets above 20–100 mM NaCl. Interestingly, for variants GGWGWG and WYYWYY without salt, aggregates are observed but with the addition of minimal NaCl, more droplet-like structures emerge. Scale bars, 10 μm.

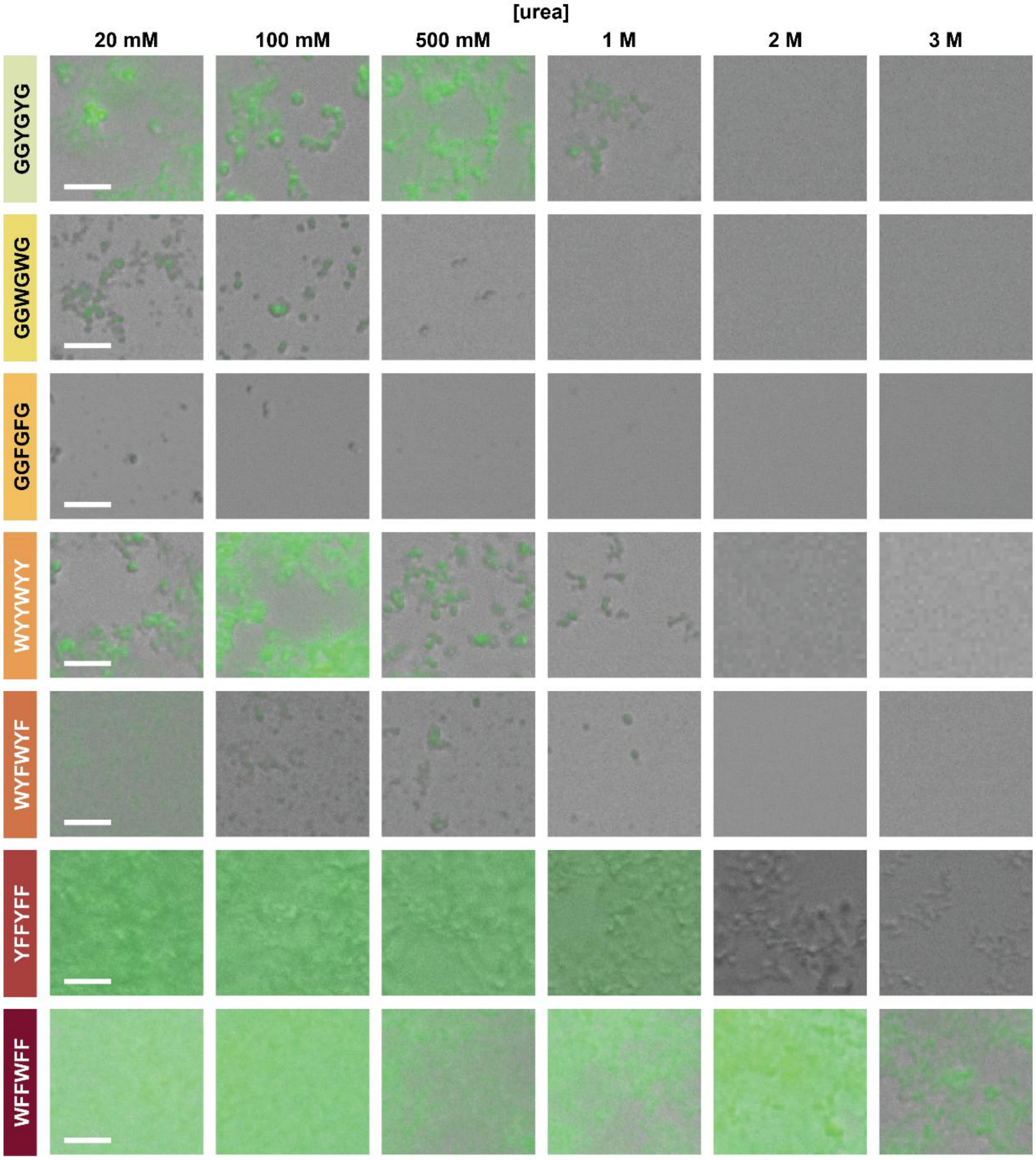


**Figure S9 | *In vitro* condensates of aromatic tagged GFP with urea.** Aromatic GFP with 8 w/v% PEG in 10 mM tris buffer was mixed with increasing concentrations of urea and imaged using widefield brightfield and green fluorescence microscopy at a constant green laser intensity. The addition of urea solubilized the droplets at concentrations as low as 20 mM urea for GGFGFG and above 3 M urea for WFFWFF, an indication of hydrogen bonding as a contributing interaction for *in vitro* phase separation of aromatic GFP. Scale bars, 10 μm.

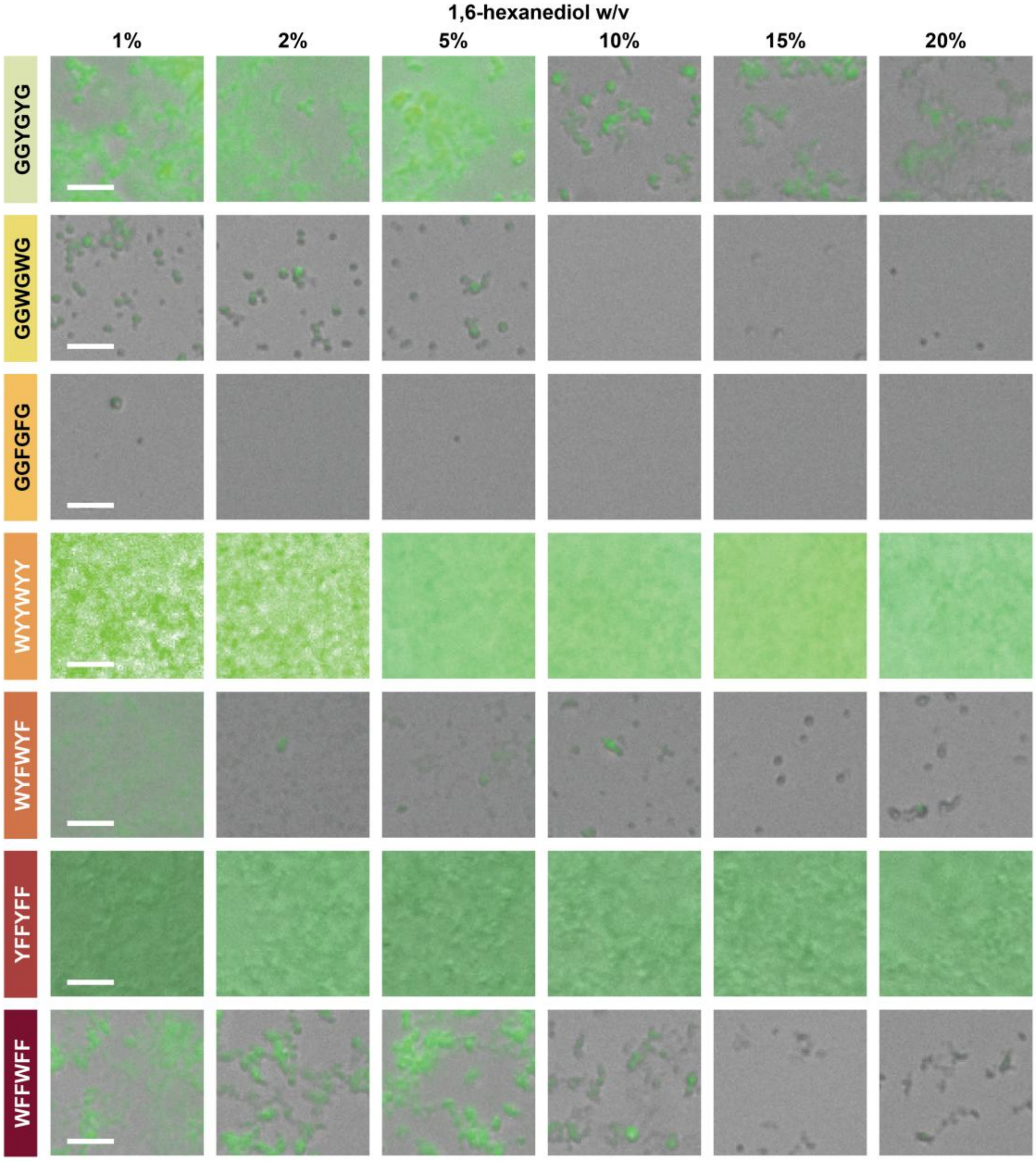


**Figure S10 | *In vitro* condensates of aromatic tagged GFP with 1,6-hexanediol.** Aromatic GFP with 8 w/v% PEG in 10 mM tris buffer was mixed with increasing concentrations of 1,6-hexanediol and imaged using widefield brightfield and green fluorescence microscopy at a constant green laser intensity. The addition of hexanediol affected the panel of aromatic tagged GFP differently, an indication that hydrophobic interactions had varying contributions to the *in vitro* phase seapration of aromatic GFP. Scale bars, 10 µm.

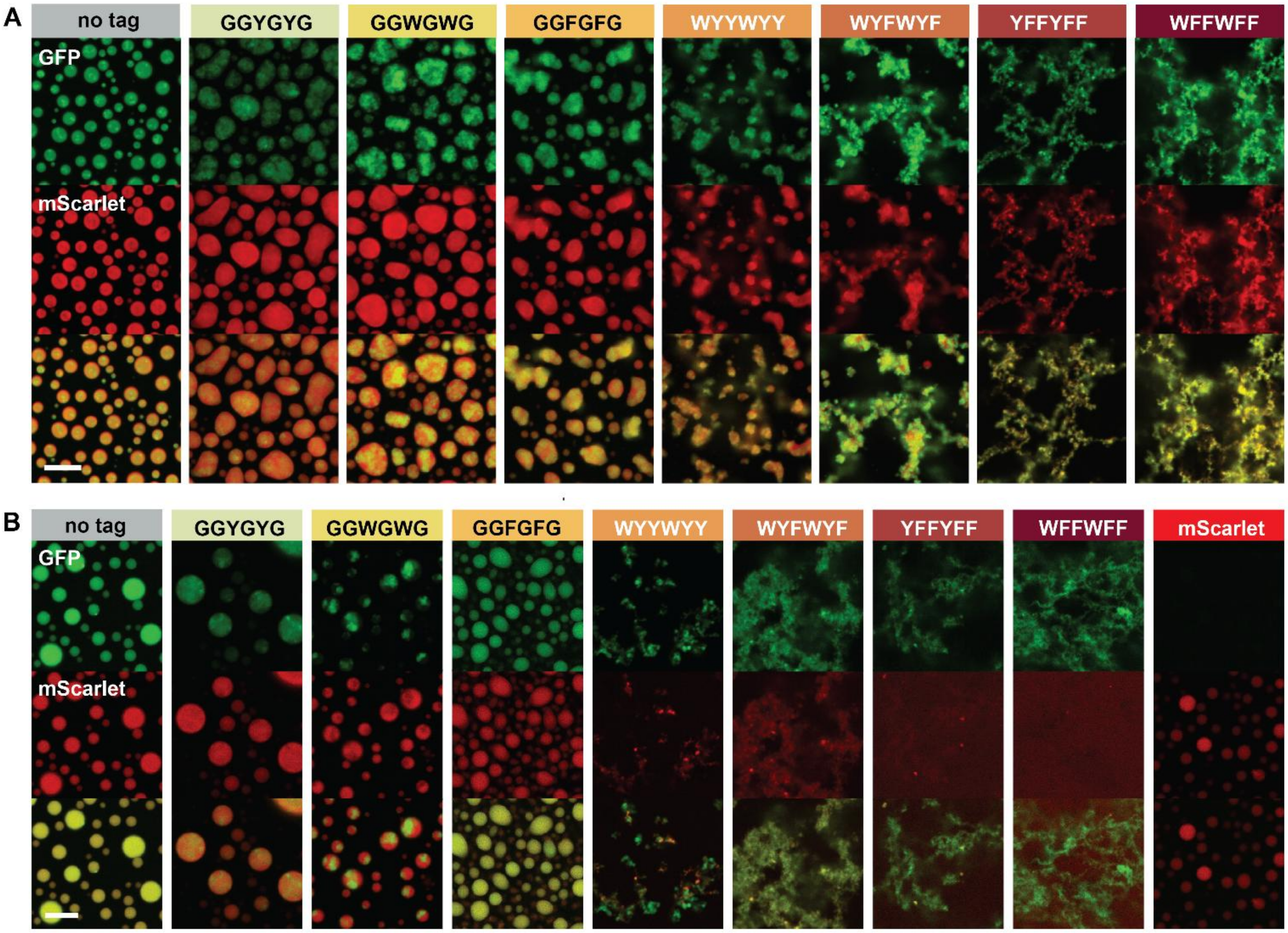


**Figure S11 | Condensed phases of all aromatic tagged GFP with cationic mScarlet and RNA through *in vitro* phase separation.** Equal mass concentrations of aromatic GFP and cationic mScarlet in 8% w/v PEG in 10 mM tris buffer were prepared **A)** without torula yeast RNA and **B)** with torula yeast RNA and imaged using confocal microscopy. Images from A and B for GFP with no tag, GGWGWG, WYFWYF, and WFFWFF appear in Figure 4 in the main text. Scale bars, 10 μm.

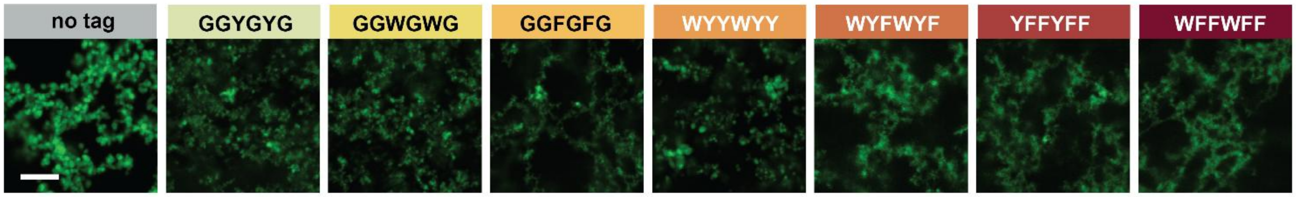


**Figure S12 | Interactions of aromatic tagged GFP with \RNA.** Aromatic tagged GFP was mixed with torula yeast RNA in 8% w/v PEG in 10 mM tris and imaged using confocal microscopy. In all cases, including for untagged GFP, amorphous aggregates were observed. Scale bar, 10 µm.

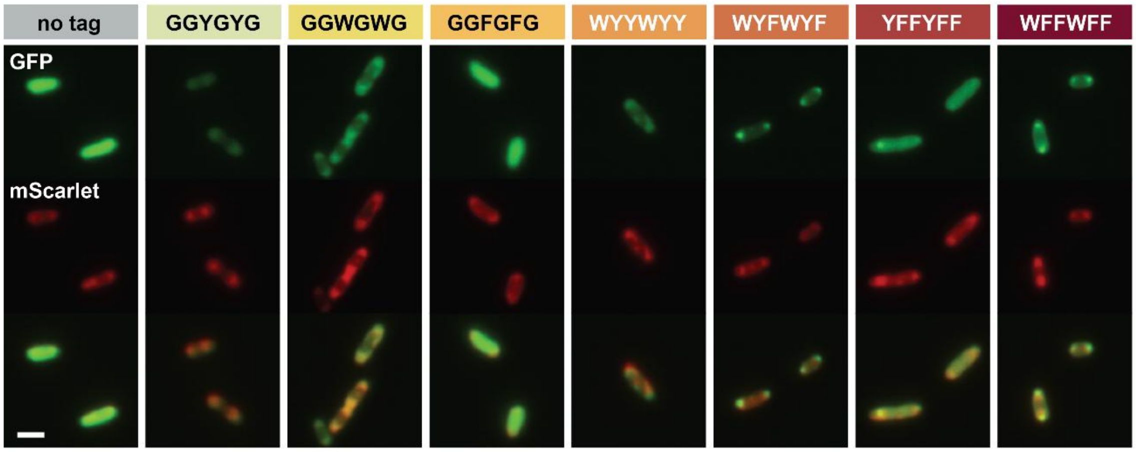



**Figure S13 | Co-expression of GFP with aromatic tags and mScarlet with a cationic tag in *E. coli* 2.5 h post induction.** *E. coli* with bicistronic vectors were imaged using widefield fluorescence microscopy 2.5 h after inducing protein expression. Select variants appear in the main text in Figure 5A. All variants expressed the same cationic tagged mScarlet (upstream gene) with different aromatic tagged GFP (downstream gene). Scale bar, 2 µm.

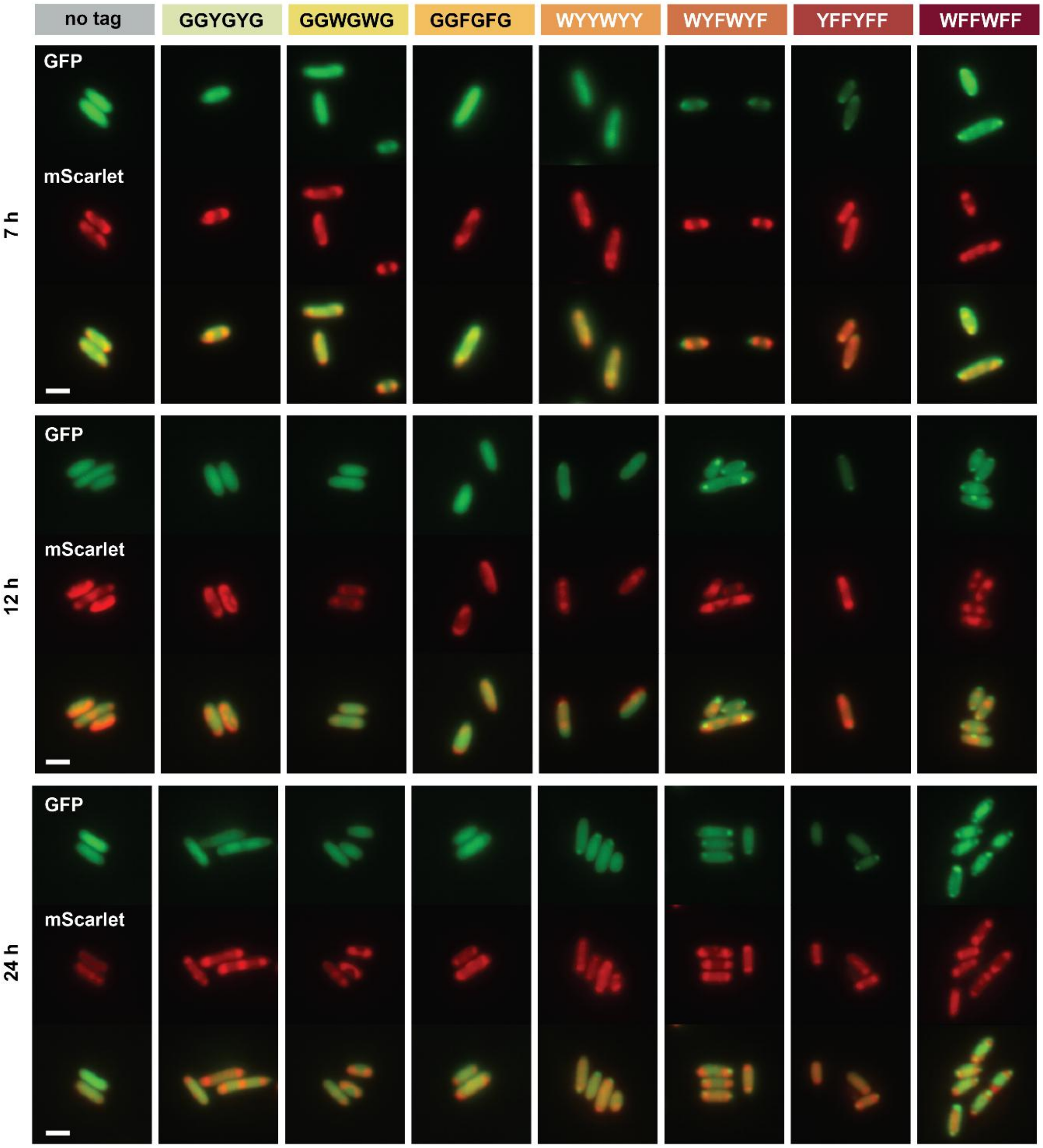



**Figure S14 | Co-expression of GFP with aromatic tags and mScarlet with a cationic tag in *E. coli* at longer times post induction.** *E. coli* with bicistronic vectors were imaged using widefield fluorescence microscopy 7, 12, and 24 h after inducing protein expression. Select variants for the 24 h post induction time point appear in the main text in Figure 5B. All variants expressed the same cationic tagged mScarlet (upstream gene) with different aromatic tagged GFP (downstream gene). Scale bars, 2 μm.

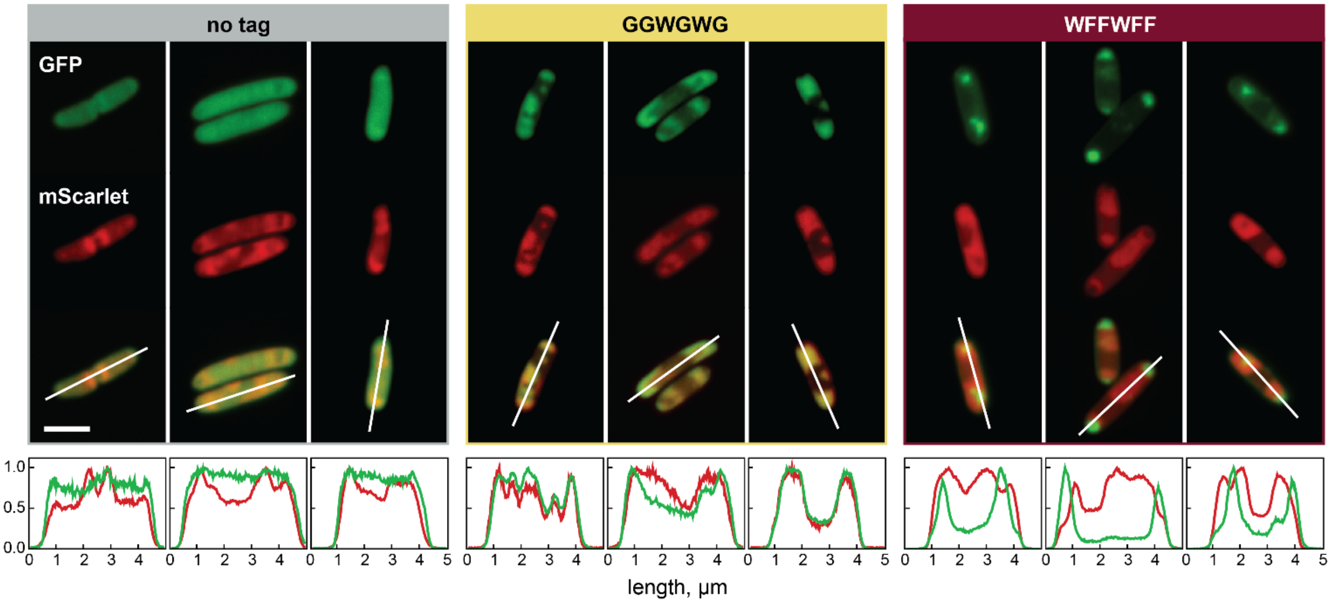


**Figure S15 | Line scan anlaysis of select *E coli* variants co-expressing aromatic tagged GFP and cationic tagged mScarlet.** SoRa microscopy images appear in the main text in Figure 5C. Fluorescence intensities normalized per channel per cell. Scale bar, 2 μm.
